# Next Generation [⁶⁴Cu]Cu-NODA-anti-IFN-g Diabody Annotates IFN-g-driven Response to Immune Checkpoint Blockade via Same-Day PET Imaging

**DOI:** 10.64898/2026.12.13.771176

**Authors:** Sajmina Khatun, Braeden Freitas, Farzaneh Rezazadeh, Amber Liles, Alexander John Deck, Allen-Dexter Saliganan, Miaki Fukuhara, Oluwatayo F. Ikotun, Nerissa T. Viola

## Abstract

Effective immune activation following checkpoint inhibition is characterized by increased interferon-gamma (IFN-γ) production within the tumor microenvironment. We previously developed a positron emission tomography (PET) agent for imaging IFN-γ using a full-length monoclonal antibody. However, long wait times between administration and imaging, and, high radiation exposure to ^89^Zr necessitates further enhancement to the probe. To address this, a second-generation radiotracer, [⁶⁴Cu]Cu-NODA-anti-IFN-γ diabody (Db) was developed for same-day, non-invasive imaging of IFN-γ. Competitive blocking studies established the specificity of the radiotracer. Visualization of syngeneic CT26 colorectal tumors was achieved within three hours post-injection. Importantly, the probe detected higher IFN-**γ** produced in tumors treated with anti-PD-1 and anti-CTLA-4, which was validated via ELISA and *in situ* hybridization, confirming the tracer’s ability to accurately delineate immune responses. Double rechallenges with CT26 of treated mice with complete tumor rejection demonstrated memory response, whereas tumor growth was observed during the third rechallenge, suggesting immune exhaustion. Splenic cytokine profiling further demonstrated a distinct peripheral immune signature in treatment responders, with IL-1α, IL-1β, TNF-α, CCL3, and CCL4 significantly elevated compared to untreated and non-responding mice. Collectively, these findings support [⁶⁴Cu]Cu-NODA-anti-IFN-γ Db as a robust PET imaging biomarker of immunotherapy response and immune dynamics within the tumor microenvironment.

**Graphical Abstract:** 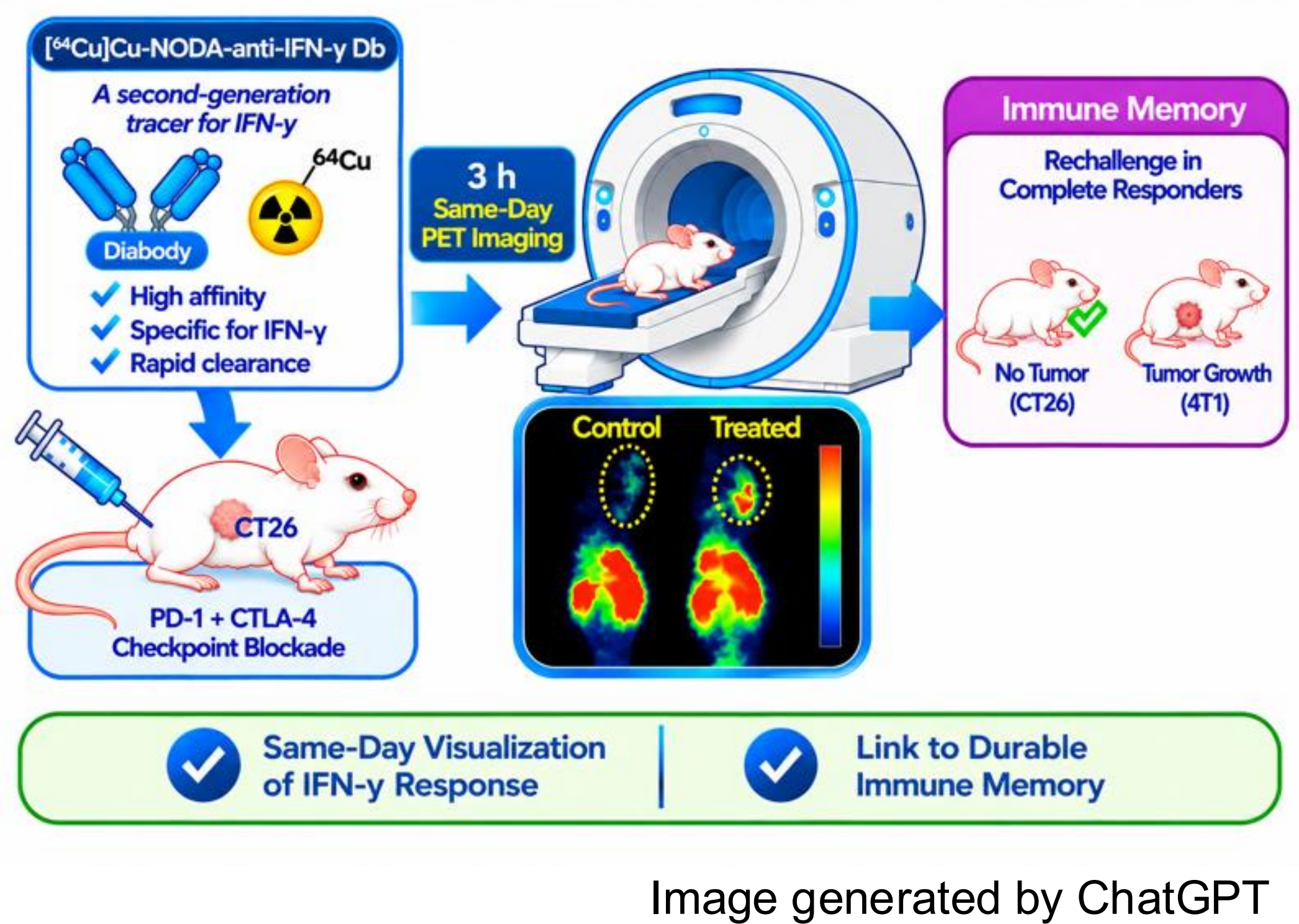

**Significance:** The ability to non-invasively and dynamically assess immune activation is critical for accelerating the assessment of emerging immune-targeted therapies. Although IFN-γ is a key mediator of effective antitumor immunity, there is a dearth of clinical tools to directly visualize its production *in vivo* and *in situ*. Here, we developed a second-generation radiotracer, [⁶⁴Cu]Cu-NODA-anti-IFN-γ diabody, that enables same-day PET imaging of IFN-γ secreted following immune checkpoint blockade. By providing a rapid, sensitive, and noninvasive measure of treatment-induced immune activation, this approach has the potential to facilitate early evaluation of therapeutic efficacy, guide selection and optimization of immunotherapeutic strategies, and support the clinical translation of immune-based therapies and vaccines.

## Introduction

Immunotherapy has emerged as a transformative modality in oncology, offering durable responses in cancers that were historically difficult to treat, such as melanoma, non-small cell lung cancer (NSCLC), and renal cell carcinoma [1,2]. Unlike conventional therapies, which primarily target tumor cells directly, immunotherapy leverages the host immune system to recognize and eradicate malignant cells. By stimulating endogenous antitumor immunity, immunotherapy has redefined cancer treatment paradigms, highlighting the potential for long-term tumor control and durable remission [2,3]. Despite these successes, outcomes remain highly variable across cancer types. The heterogeneous nature of tumor-immune interactions, combined with an immunosuppressive tumor microenvironment (TME), presents significant barriers to achieving consistent therapeutic efficacy [4,5]. A major challenge in advancing immunotherapy is the lack of sensitive, real-time tools for evaluating immune activation within the TME [2]. Conventional imaging modalities, including computed tomography (CT) and magnetic resonance imaging (MRI), are largely limited to assessing tumor volumetric changes [6,7]. These anatomical assessments often lag behind dynamic immunological events and may be misleading due to phenomena known as pseudo-progression, in which immune cell infiltration transiently increases lesion size before tumor regression occurs [8]. Consequently, there is an urgent need for molecular imaging approaches that can dynamically assess immune activation and predict response to therapy [9,10].

Positron emission tomography (PET) offers this opportunity, enabling non-invasive, quantitative visualization of molecular and cellular processes within the TME [11]. PET imaging agents targeting several T lymphocyte-surface molecules including CD3 [12], CD8 [13], OX40 [14] and ICOS [15] have been developed, while other tracer visualize markers of activation like granzyme B [16] and the chemokine CXCL9 [14]. Among potential immunological biomarkers, interferon-gamma (IFN-γ) has emerged as a critical indicator of antitumor immune activation. IFN-γ is a pleiotropic proinflammatory cytokine predominantly produced by activated CD8⁺ cytotoxic T lymphocytes (CTLs), Th1 helper cells, and natural killer (NK) cells [17,18]. Upon binding to its receptor (IFNγR), IFN-γ initiates intracellular signaling cascades that regulate transcription of numerous immune-related genes [17,19]. Functionally, IFN-γ enhances antigen presentation by upregulating MHC class I and II molecules, activates macrophages and dendritic cells, and promotes chemokine secretion to recruit effector cells into the TME. Beyond these immunomodulatory effects, IFN-γ directly impacts tumor biology by inhibiting angiogenesis, suppressing proliferation, and inducing apoptosis [18]. Elevated levels of IFN-γ within the TME are strongly associated with effective immune responses and tumor regression, whereas impaired IFN-γ signaling correlates with immune evasion, tumor progression, and resistance to immunotherapy [20,21]. These properties make IFN-γ not only a mechanistic effector of antitumor immunity but also a compelling biomarker for evaluating the efficacy of immune-based therapies.

Immune checkpoint blockade (ICB) represents a key strategy in modern immunotherapy. Antibodies targeting inhibitory receptors such as PD-1, PD-L1, and CTLA-4 function by releasing the brakes on T-cell activation, thereby enhancing antitumor cytotoxicity [22,23]. Clinically, ICB has demonstrated unprecedented outcomes in several malignancies; however, only a fraction of patients achieve durable responses, emphasizing the need for predictive and dynamic biomarkers to guide treatment decisions [24,25]. Measuring IFN-γ production *in vivo* provides a direct readout of T-cell-mediated immune activation, potentially enabling early discrimination between responders and non-responders and informing the rational design of combinatorial immunotherapy strategies [26].

Our group has previously pioneered PET imaging of IFN-γ using a full-length ^89^Zr-labeled monoclonal antibody. This approach successfully detected therapy-induced changes in IFN-γ secretion and stratified responders from non-responders in preclinical models [27,28]. Nevertheless, the long circulation half-life of full-length antibodies necessitated extended waiting periods between tracer administration and imaging to achieve adequate tumor-to-background contrast, limiting its practical utility [29]. To address these limitations, we developed diabody (Db, MW ∼50 kDa) constructs with optimized pharmacokinetics for rapid clearance and high tumor-specific binding [30]. The lead diabody clone retained specificity comparable to the full-length antibody and was subsequently radiolabeled with ^64^Cu (t_1/2_∼12.7 h) using the NODA chelator. This design could enable earlier imaging while maintaining high contrast, providing a more practical and clinically translatable platform for dynamic monitoring of immune responses.

In the current study, we report the development and evaluation of [^64^Cu]Cu-NODA-anti-IFN-γ Db to noninvasively detect IFN-γ production at earlier time points in a syngeneic CT26 colorectal cancer model. We mechanistically probed immune cells that contribute to endogenous IFN-γ production in CT26 tumors in the absence of CD8^+^ T cells. We next tested the radiotracer’s potential to delineate tumors treated with anti-PD-1 and anti-CTLA-4 ICB, comparing tracer uptake with tumor growth and expression of IFN-γ in sera and tumor tissues. Within treated cohorts, subjects with high IFN-γ PET uptake that also demonstrated complete tumor rejection underwent multiple rechallenges with CT26 or 4T1 to test for memory response. In addition, peripheral cytokine profiles were evaluated to characterize systemic immune activation and identify immune signatures associated with treatment response in untreated controls, responders, and non-responders.

## Materials and Methods

### Cell culture and tumor models

CT26 cell lines were obtained from the Animal Model and Therapeutics Evaluation Core (AMTEC) at Wayne State University (WSU). Cell lines were authenticated and routinely tested for mycoplasma contamination using the MycoAlert™ Mycoplasma Detection Kit (Lonza). Cells were maintained at 37 °C in a sterile, humidified incubator with 5% CO₂ in RPMI-1640 medium supplemented with 10% fetal bovine serum (FBS), 1% penicillin-streptomycin, and 20 mM L-glutamine.

All animal studies were conducted in accordance Institutional Animal Care and Use Committee (IACUC) approved protocol (IACUC # 23-10-6206) and the Division of Laboratory Animal Resources (DLAR) at WSU. For tumor implantation, CT26 (2 × 10⁵ cells) were subcutaneously injected into the shoulder of 6-8-week-old BALB/c syngeneic mice. Tumor growth was monitored two to three times per week using digital Vernier calipers. Tumor volume was calculated using the ellipsoid formula: Volume = (length × width × height × π)/6. Food and drinking water were provided *ad libitum*. Studies were performed once tumors became palpable. All animals were euthanized via CO_2_ asphyxiation (<8 L/min).

### IFN-γ neutralization assay

B16-Blue^TM^ IFN-γ reporter cells stably transfected with secreted embryonic alkaline phosphatase (SEAP) reporter (InVivo Gen) were grown in a sterile environment at 5 % CO_2_ and 37 °C in Dulbecco’s Modified Eagle’s (DMEM) High Glucose media supplemented with 10 % FBS, 1 % penicillin and streptomycin, 1 % Normocin, 1 % Zeocin. Unmodified, non-radioactive Db (5 - 125 μg) was incubated and allowed to bind to 1 mg of mouse IFN-γ (GenScript Z02986-1) for 1 h at 37°C. Following incubation, the complex was then exposed to the B16-Blue cells (∼75,000 cells/well) and incubated overnight. IFN-γ alone was added in separate wells, serving as controls. After overnight incubation at 37 °C, QUANTI-Blue solution was added to the cells for over 6 h to detect SEAP at 640 nm (SpectraMax).

### Diabody conjugation and radiochemistry

The anti-IFN-γ Db (clone: HL-11, Lytic, LLC) was conjugated to 2,2′-(7-(4-isothiocyanatobenzyl)-1,4,7-triazonane-1,4-diyl) diacetate (NCS-MP-NODA, CheMatech, Cat: C 110) at a Db-to-NODA molar ratio of 1:10 for 1 h at 37 °C with continuous mixing in saline. The resulting NODA-Db conjugate was purified using Thermo Scientific™ Zeba™ Spin Desalting Columns (7K MWCO, Cat: 89877). For radiolabeling, [⁶⁴Cu]CuCl₂ (1 mCi, 37 MBq) was incubated with NODA-Db (0.2 mg, 4 nmol) in 0.1 M ammonium acetate, pH ∼ 5.5 for 1 h at room temperature, with a target specific activity of ∼185 MBq/mg (5 mCi/mg or 9.25 MBq/nmol). Radiochemical purity (>95%) and yields (>85%) were confirmed via radio-instant thin-layer chromatography (radio-iTLC) using a silica gel-impregnated microfiber as the solid phase (iTLC-SG; Agilent Technologies, Cat. SGI0001) with 50 mM ethylenediaminetetraacetate in 100 mM ammonium acetate as the mobile phase. The resulting radiotracer was tested for *in vitro* stability in saline at 37 °C up to 120 h via radio-iTLC. *In vivo* stability of the [⁶⁴Cu]Cu-NODA-anti-IFN-γ Db) was evaluated in separate cohorts of mice (n = 3). Following intravenous administration of the radiotracer, blood samples were collected from the animals at predetermined time points (0, 24, 48, and 72 h post-injection (p.i.)). Blood samples were centrifuged at 2,000 × g for 10 min to separate the serum. The upper serum fraction was carefully collected and analyzed by radio-iTLC to assess the integrity and stability of the radiolabeled [⁶⁴Cu]Cu-NODA-anti-IFN-γ Db over time.

### Biolayer interferometry (BLI)

Biolayer interferometry (BLI) experiments were performed (Sartorius Octet Red96, Octet Data Acquisition Software v8.1) to analyze and compare the binding affinities of the Db, NODA-Db to mouse (m) (Z02916-1, GenScript) and human (h) (Z02915-1, GenScript) IFN-γ. The full-length anti-IFN-γ IgG (clone: AN-18) served as a positive control while a non-specific IgG antibody (BioXCell, Cat: BE0083) was used as a negative control. Kinetic data, including association, dissociation, and equilibrium dissociation constant, were analyzed and globally fitted to a 1:1 binding model (Octet Data Analysis Software v7.1). All experiments were performed in replicates (n=3) to ensure reproducibility.

### *In vitro* specificity assays

To determine binding affinity, the radiotracer (1-5400 nM) was added to mIFN-γ for 1 h at room temperature. Wells were washed to remove any unbound activity. For the blocking study, a 10-fold excess of either cold Db or full-length antibody (BioXcell clone: AN-18) was added to 25 μg of mIFN-γ coated wells 15 min prior to the addition of the radiotracer (30 nM). Bound and unbound activities were measured via a gamma counter (Perkin Elmer 2480 Wizard^2^).

### Limit of detection study of [^64^Cu]Cu-NODA-anti-IFN-γ Db using PET Imaging

Serial dilutions of mIFN-γ protein were plated in wells in 0.1 M sodium carbonate/bicarbonate buffer (pH 9) and incubated at 4 °C overnight. The coating buffer was then discarded, and wells were washed three times with 100 mL of 0.05 % Tween-20 in 1× PBS wash buffer. Non-specific binding sites were blocked by incubation with 200 µL of 1 % bovine serum albumin in wash buffer for 1 h at room temperature and washed thereafter. Subsequently, 185-370 kBq (5-10 µCi) of [^64^Cu]Cu-NODA-anti-IFN-γ Db was added to each well and incubated at room temperature for 1 h, after which wells were washed twice. PET imaging of the wells (Bruker Albira Si PET/CT) was performed. Volumes of interest (VOIs) were calculated using Imalytics Preclinical 3.1 software.

### Biodistribution and *in vivo* competitive binding assay

To assess tissue distribution, CT26 tumor-bearing mice (n = 3 per time point) received an intravenous injection of 0.75 MBq (∼20 μCi) of the radiotracer. For blocking studies, mice received anti-IFN-g IgG (clone: AN-18, Invitrogen, Cat: 14-7313-85) 72 h prior to tracer administration. Mice were euthanized by CO₂ asphyxiation (up to 8 L per min) at 3, 6, and 24 h p.i. Blood was collected immediately via cardiac puncture. Selected organ tissues were excised and analyzed for radioactivity using a gamma counter. Tracer uptake in each tissue was expressed as the percentage of injected activity per gram of tissue (%IA/g), calculated after correcting for radioactive decay, normalizing to the injected dose, and accounting for tissue wet weight.

### Immune checkpoint blockade (ICB)

CT26 tumor-bearing mice were divided into two cohorts: an untreated group (n=9) and a treated group (n=17). The treated mice received three rounds of immunotherapy on days 3, 6, and 9, consisting of 200 μg of anti-PD-1 and 100 μg of anti-CTLA-4, while the untreated mice received vehicle. All injections were administered intraperitoneally (i.p.).

### IFN-γ PET imaging

CT26 tumor-bearing mice were intravenously administered [⁶⁴Cu]Cu-NODA-anti-IFN-γ Db (7.4 MBq, 150-200 μCi) via the lateral tail vein. PET scans were acquired at 3, 6 and 24 h p.i. During imaging, mice were anesthetized with 2 % isoflurane in O_2_ to minimize motion. PET images were reconstructed using maximum-likelihood expectation maximization (12 iterations) with a 0.75-mm voxel resolution. VOIs were manually delineated on sequential image slices (n > 3) using Imalytics Preclinical 3.1 software and expressed as the percentage of injected activity per volume of tissue in milliliter (%IA/mL).

### Measurement of IFN-γ protein levels in tumors, sera, and in situ hybridization (ISH)

Following PET imaging acquisition, the treated (n=7) and untreated (n=4) mice were euthanized, with blood and tumor tissues collected to measure IFN-γ concentrations. Blood samples were centrifuged at 3,000 rpm for 10 min to obtain sera, which were then stored at -80 °C for decay-in-storage prior to analysis. Tumors were excised, weighed, and dissociated using a tissue dissociator (MACS Miltenyi) and stored at -20 °C to decay. IFN-γ concentrations in both sera and tumor lysates were assessed by Enzyme-Linked Immunosorbent Assay (ELISA) (RayBio Mouse IFN-gamma ELISA Kit, Cat: ELM-IFNg-CL), with absorbance measured at 450 nm (SpectraMax).

Formalin-fixed, paraffin-embedded (FFPE) tumor tissues were sectioned at 5-µm thickness and mounted on glass slides. Tissue sections were processed for hematoxylin and eosin (H&E) staining or RNAscope *in situ* hybridization according to the manufacturer’s instructions. *Ifng* and *Cd8a* mRNA transcripts were detected using RNAscope ISH probes (ACD/Bio-Techne). Briefly, sections were deparaffinized, subjected to target retrieval and protease treatment, and hybridized with the respective probes, followed by signal amplification and chromogenic detection according to the RNAscope protocol. Appropriate positive and negative controls were included to confirm assay performance and specificity. Whole-slide images were acquired and analyzed using HALO image analysis software (Indica Labs; RRID:SCR_018350).

### Immunohistochemistry and quantification

Tumors were analyzed for CD8 and programmed death ligand 1 (PD-L1) expression by immunohistochemistry (IHC). Paraffin-embedded tumor tissue sections were deparaffinized and rehydrated through a graded alcohol series. Antigen retrieval was performed using a citrate-based buffer, followed by quenching of endogenous peroxidase activity with 3% hydrogen peroxide. The sections were blocked with normal serum and incubated overnight at 4°C with either an anti-CD8α primary antibody (Cell Signaling, 98941) or anti-PD-L1 primary antibody (Cell Signaling, 80517). After washing with phosphate-buffered saline (PBS), the sections were incubated with an HRP-conjugated secondary antibody. Immunoreactivity was visualized using 3,3′-diaminobenzidine (DAB), followed by hematoxylin counterstaining. The sections were subsequently dehydrated through graded ethanol and xylene and mounted for microscopic examination. Whole slide scans were quantified for PD-L1 utilizing Halo (Indica Labs). PD-L1 staining was calculated on a per-cell basis alongside stain intensity. Resulting statistics were calculated utilizing GraphPad Prism v. 11.

### Immune-cell depletion and flow cytometry

Mice received a depletion regimen consisting of anti-CD8 (BioXcell, Clone 53-6.7), anti-CD4 (BioXcell, Clone: GK1.5), and anti-asialo GM1 (Wako 986-10001) antibodies before CT26 tumor implantation. Anti-CD8 antibody (500 µg, i.p.) was administered on days −4, −1, 3, 7, and 11; anti-CD4 antibody (500 µg, i.p.) was administered on days −3 and −1; and anti-asialo GM1 antibody (15 IU, i.p.) was administered on days −2 and −1. CT26 cells (2×10^5^) were implanted on day 0. IFN-γ PET imaging was performed on day 12, after which tumors and spleens were collected for flow-cytometric evaluation.

Tumors and spleens from depletion-treated (n=5) and untreated control (n=4) were stored in MACS Tissue Storage Solution (Miltenyi Biotec Cat No. 130-100-008) for 24 h before processing. Tumors were dissociated using a gentleMACS Octo Dissociator with Heaters (Miltenyi Biotec; 130-096-730). Isolated cell pellets were resuspended in 1 mL of FACS buffer and treated with 10 mL of red blood cell (RBC) lysis buffer containing 150 mM ammonium chloride, 10 mM sodium bicarbonate, and 1 mM ethylenediaminetetraacetic acid, pH 7.4. The suspension was vortexed and incubated at 25 °C for 3 min in 10 mL of RBC lysis buffer. After RBC lysis buffer was removed by centrifugation, the sample was resuspended in 3 mL of FACS buffer, and cell count was determined using a Vi-CELL XR Cell Viability Analyzer (Beckman). Single-cell suspensions were plated at 2×10^5^ cells per well in a 96-well plate, incubated with Fc Block (BD Biosciences; 553141) for 5 min, and stained with LIVE/DEAD Fixable Far Red Dead Cell Stain (Thermo Fisher Scientific; L10120) for 30 min. Cells were stained with antibodies against CD45-VioGreen (Miltenyi Biotec; 130-110-665), CD4-BV570, CD8α-Alexa Fluor 488, NKp46-PE-Cy7, and PD-L1-BV650 (BioLegend; 100542, 100723, 137618, and 124336, respectively). Staining conditions are as follows: 0.33 μL α-CD45-VioGreen, 5.0 μL α-CD4-BV570, 0.25 μL α-CD8-AF488, 5.0 μL α-NKp46-PE-Cy7, or 2.5 μL α-PDL1-BV650 per 1 x 10^6^ cells/beads followed by a 30 min incubation at 4 °C. After three washes, cells were resuspended in 300 μL FACS buffer and analyzed using a MACSQuant Analyzer 16 flow cytometer (Miltenyi Biotec). Compensation was established using single-stained UltraComp eBeads (Thermo Fisher Scientific, 01-222-42), with unstained and viability-dye controls included. Data were analyzed using FlowLogic version 1.3 (Inivai™) according to the gating strategy shown in **Figure S1**. Following exclusion of debris, doublets, and nonviable cells, CD8⁺ and CD4⁺ populations were quantified within the CD45⁺ leukocyte compartment, NK cells were identified as CD45⁺NKp46⁺ cells, and tumor-cell PD-L1 expression was evaluated within the CD45⁻ compartment. CD3 staining was excluded because inadequate separation of positive and negative populations prevented reliable gating; accordingly, CD4⁺ and CD8⁺ populations were defined by surface-marker expression within the CD45⁺ compartment without requiring CD3 co-expression.

### Tumor rechallenge

To evaluate long-term immune protection and assess the durability and specificity of the antitumor immune response, mice that exhibited high IFN-γ tracer uptake and complete regression of the primary CT26 tumors following ICB were selected for tumor rechallenge. These complete responders were subsequently rechallenged by inoculating either CT26 or 4T1 tumor cells on Day 30 after the first tumor inoculation (the last dose of ICB was administered on Day 9) to assess homo- and heterologous immune memory recognition, respectively. Repeat rechallenges with CT26 were performed on Days 119 and 160.

### Luminex cytokine and chemokine profiling of peripheral lymphoid tissue

Spleen lysates from untreated control (n=8) and ICB-treated mice were analyzed using a 32-plex magnetic-bead Luminex assay (MilliporeSigma, Burlington, MA). Treated mice were stratified as responders (n=6) or non-responders (n=10) based on tumor growth inhibition. Responders were defined as mice exhibiting sustained tumor regression or significant inhibition of tumor growth compared with untreated controls, whereas non-responders showed continued tumor progression despite therapeutic intervention. Spleens were harvested, weighed, and homogenized in 500 µL of 1× lysis buffer supplemented with 1.5 mL of 1× sample dilution buffer using a gentleMACS Dissociator for 1 min. Homogenates were incubated at 60 °C for 30 min, followed by 30 min at room temperature, homogenized again for 1 min, and filtered through gentleMACS™ C Tubes. The clarified spleen lysates were stored at −20 °C until analysis. Undiluted spleen lysate (5 µL) was incubated with 5 µL of magnetic beads overnight at 4 °C with agitation. Plates were washed twice using a BioTek ELx405 plate washer, after which 25 µL of biotinylated detection antibody was added and incubated for 1 h at room temperature. Streptavidin-phycoerythrin conjugate (25 µL) was subsequently added and incubated for 30 min at room temperature. Following two additional washes, beads were resuspended in sheath fluid and analyzed using a Luminex 200 instrument. Analyte concentrations were calculated from analyte-specific standard curves and reported in pg/mL. The panel included IL-1α, IL-1β, IL-2, IL-3, IL-4, IL-5, IL-6, IL-7, IL-9, IL-10, IL-12p40, IL-12p70, IL-13, IL-15, IL-17, IFN-γ, TNF-α, CCL2/MCP-1, CCL3/MIP-1α, CCL4/MIP-1β, CCL5/RANTES, CCL11/eotaxin, CXCL1/KC, CXCL2/MIP-2, CXCL5/LIX, CXCL9/MIG, CXCL10/IP-10, G-CSF, GM-CSF, M-CSF, LIF, and VEGF.

### Data and statistical analysis

Statistical analyses were performed using GraphPad Prism, version 9.02, unless otherwise specified. Data are presented as mean ± standard deviation (SD). For the biodistribution study, unpaired t-tests were used to compare blocking versus unblocked groups and PD-L1 staining quantification. For VOI measurements and ELISA data, Mann-Whitney tests were applied. A P-value < 0.05 was considered statistically significant.

For Luminex profiling, analytes were included for formal statistical analysis when no more than 20% of measurements across the complete dataset were below the limit of detection (LOD). Values below the LOD were assigned to the corresponding assay LOD. Sixteen analytes met this criterion: eotaxin, IL-1α, IL-1β, IL-2, IL-4, IL-9, CXCL10/IP-10, CXCL1/KC, CCL2/MCP-1, CCL3/MIP-1α, M-CSF, CXCL9/MIG, CCL5/RANTES, CCL4/MIP-1β, VEGF, and TNF-α. Differences among control, non-responder, and responder groups were evaluated by one-way ANOVA followed by Tukey’s multiple-comparisons test using GraphPad Prism version 10.5.0. Analytes that did not meet the detection criterion were excluded from inferential analyses but are reported descriptively in **Table S1** (Data are presented as mean ± SD).

## Results

### The anti-IFN-γ diabody exhibits specificity to mouse IFN-γ without disrupting the cytokine’s downstream signaling

To test whether the anti-IFN-γ Db perturbs the function of IFN-γ, a neutralization assay was conducted using B16-Blue IFN-γ reporter cells, which secrete SEAP upon IFN-γ-induced activation of JAK/STAT1 signaling. Levels of released SEAP were comparable between IFN-γ alone and in the presence of the anti-IFN-γ Db at all tested concentrations (**Figure 1A**), indicating that binding of the Db to IFN-γ did not affect cytokine function.

**Figure 1.**
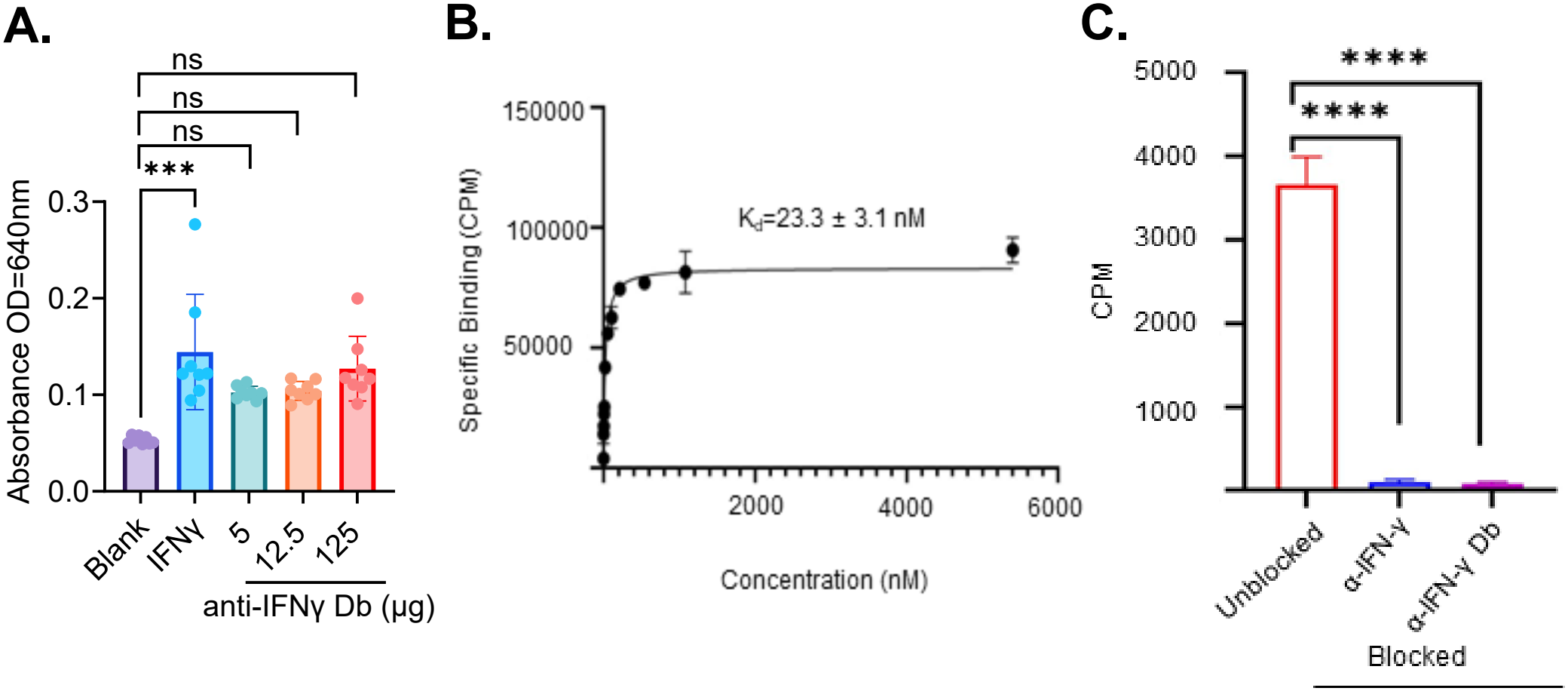
*In vitro* characterization of the specificity and binding properties of the anti-IFN-γ diabody (Db). (A) Neutralization assay showing the effect of increasing amounts of anti-IFN-γ Db (5, 12.5, and 125 μg) on IFN-γ-associated absorbance, compared with the blank control and IFN-γ condition. (B) Specific binding assay showing the concentration-dependent binding of the anti-IFN-γ Db, with an estimated binding affinity, K_D_, of 23.3 ± 3.1 nM. (C) *In vitro* binding of [⁶⁴Cu]Cu-NODA-anti-IFN-γ Db to mIFN-γ co-incubated with an excess of either the full-length anti-IFN-γ IgG (**α**-IFN-γ) or the anti-IFN-γ Db (**α**-IFN-γ Db) displayed significantly reduced uptake compared to unblocked wells. Data are presented as mean ± SD. ***P < 0.001; ****P < 0.0001; ns = not significant.

BLI confirmed that both the Db and its NODA-conjugated form specifically recognized mouse IFN-γ (**Figure S2A**). In contrast, the nonspecific IgG showed no detectable binding to the cytokine under the tested conditions (**Figure S2B**). Kinetic analysis showed that the Db exhibited a faster association rate than Db-NODA, while both constructs displayed dissociation rates on the order of 10⁻⁴ s⁻¹ (**Table 1, Figure S2C-D)**. The mean dissociation constants (K_D_) were 585 ± 436 pM for Db and 1260 ± 1440 pM for Db-NODA. Thus, Db-NODA had an approximately two-fold higher mean (K_D_) than the unconjugated Db, indicating weaker apparent binding affinity. In comparison, the anti-IFN-γ IgG positive control exhibited a mean K_D_ of 3.50 ± 3.54 pM, approximately 167-fold and 360-fold higher binding affinity compared to the Db and Db-NODA, respectively (**Table 1, Figure S2E-H**).

**Table 1:** Binding kinetic parameters determined by bio-layer interferometry (BLI) for mIFN-γ. Data are presented as mean ± standard deviation (SD).

| **Sample** | **K<sub>D</sub> (pM)** | **k<sub>on</sub> (1/Ms)** | **k<sub>off</sub> (1/s)** |
|---|---|---|---|
| Db | 585 ± 436 | (7.34 ± 8.27) × 10<sup>5</sup> | (2.48 ± 1.63) × 10<sup>−4</sup> |
| Db-NODA | 1260 ± 1,440 | (5.45 ± 7.14) × 10<sup>5</sup> | (1.74 ± 1.16) × 10<sup>−4</sup> |
| Anti-IFN-γ IgG<br>(Positive Control) | 3.50 ± 3.54 | (6.02 ± 7.31) × 10<sup>4</sup> | <1.00 × 10<sup>−7</sup> |
| Non-specific IgG<br>(Negative Control) | 50,300 ± 70,300 | (4.34 ± 5.99) × 10<sup>5</sup> | (7.80 ± 3.11) × 10<sup>−4</sup> |

K<sub>D</sub>: equilibrium dissociation constant, K<sub>on</sub>: association rate constant, K<sub>off</sub>, dissociation rate constant. K<sub>D</sub>: values are expressed in picomolar (pM). The kinetic rate constants retain their original units.

Radiolabeling of the NODA immunoconjugate achieved >85% radiochemical yield and >95% radiochemical purity following purification, with a specific activity of 177.6 ± 3.7 MBq/mg (4.8 ± 0.1 mCi/mg). The resulting radiotracer demonstrated *in vitro* stability in saline, remaining largely intact (>90%) over time (**Figure S3A**). The probe remained stable at 3 h p.i. *in vivo* with moderate degradation at 24 h p.i., with 61 % intact (**Figure S3B**). Using the ELISA-based assay, [^64^Cu]Cu-NODA-anti-IFN-γ Db preserved high-affinity binding to IFN-γ with a K_D_ ∼ 23.3 ± 3.1 nM (**Figure 1B**). Competitive inhibition resulted in decreased binding of [^64^Cu]Cu-NODA-anti-IFN-γ Db in the presence of excess anti-IFN-γ IgG or Db (**Figure 1C**), suggesting specificity for the cytokine.

### [^64^Cu]Cu-NODA-anti-IFN-γ PET imaging is sensitive, specific, and can be performed on the same day of administration

The binding sensitivity of the [⁶⁴Cu]Cu-NODA-anti-IFN-γ Db was evaluated across a broad range of mIFN-γ concentrations (0.5 pM to 1 µM). PET imaging showed increasing linear binding of the probe up to 100 pM of mIFN-γ, which plateaued at higher concentrations (>1,000 pM) (**Figure S4A-B**). In contrast, the control wells containing free ⁶⁴Cu in the absence of Db and mIFN-γ showed minimal PET signal, indicating negligible nonspecific signal from unbound ⁶⁴Cu. These results demonstrate that [⁶⁴Cu]Cu-NODA-anti-IFN-γ Db is capable of detecting IFN-γ at concentrations as low as 0.5 pM, establishing the PET imaging limit of detection.

To determine the optimal imaging timepoint in CT26 tumor-bearing mice, we assessed the temporal tumor accumulation and distribution at 3, 6, and 24 h p.i. Tracer uptake in the tumor was highest at 3 h, followed by a decline at 6 h and a further reduction at 24 h (**Figure 2A-B**). Image-based time-activity curves of select tissues revealed reduced activity in the blood (obtained from the heart) and non-target organs over time, consistent with systemic tracer clearance. High non-specific uptake was observed in the kidneys, while the tracer was moderately retained in the liver, suggesting that tracer elimination involves both renal and hepatobiliary clearance pathways in agreement with other Db-based imaging agents [31–33]. In contrast, uptake in the muscle remained low throughout the study. Based on the combination of high tumor uptake and acceptable background distribution, 3 h p.i. was identified as the optimal imaging time point and was therefore selected for all subsequent analyses.

**Figure 2.**
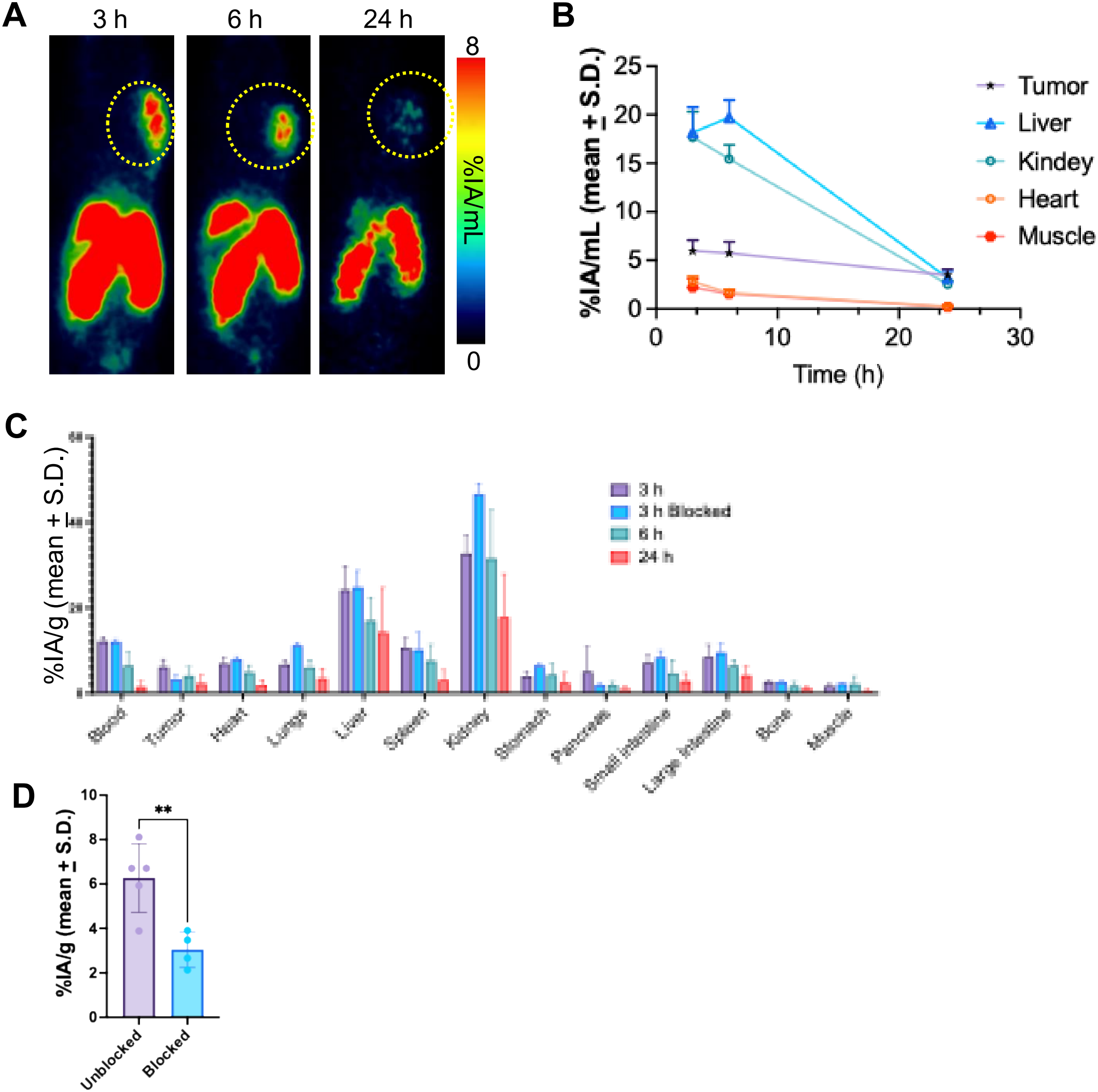
PET Imaging and Biodistribution of [⁶⁴Cu]Cu-NODA-anti-IFN-γ Db. **(A)** Representative PET images of untreated mice acquired at 3, 6, and 24 h post-injection (p.i.), highlighting 3 h as the optimal imaging time point and demonstrating a progressive decline in tracer uptake over time. **(B)** Time-dependent activity curves of radiotracer uptake in tumor and major organs. VOI-derived uptake (%IA/mL, mean ± SD) in tumor, liver, kidney, heart, and muscle at 3, 6, and 24 h p.i., indicating rapid initial accumulation in liver and kidney with subsequent clearance, while tumor uptake was at its highest at 3 h p.i. **(C)** Tissue biodistribution of [⁶⁴Cu]Cu-NODA-anti-IFN-γ Db in CT26 tumor-bearing mice at 3, 6, and 24 h p.i. with or without blocking using a 100-fold excess of anti-IFN-**γ** IgG. **(D)** Tumor uptake comparison between unblocked and anti-IFN-**γ** IgG blocked cohorts, showing significantly higher radiotracer accumulation in unblocked mice versus blocked cohort at 3 h p.i., confirming IFN-**γ-**specific binding *in vivo.* **P=0.0064.

Biodistribution and *ex vivo* blocking studies were performed in CT26 tumor-bearing mice to evaluate the pharmacokinetics (PK) and target specificity of [⁶⁴Cu]Cu-NODA-anti-IFN-γ Db (**Figure 2C-D**). At early time points (3 and 6 h p.i.), the radiotracer exhibited relatively high renal and hepatic uptake, consistent with the *in vivo* PET results. Tracer accumulation in these organs decreased over time, indicating progressive clearance by 24 h p.i., whereas minimal non-specific uptake was observed in other healthy tissues. To confirm target-specific binding, blocking experiments were conducted by administering a 300-fold molar excess of unlabeled parent anti-IFN-γ IgG 72 h before radiotracer injection. Pre-blocking resulted in a marked two-fold reduction in tracer uptake within the tumor (**Figure 2D**), supporting specific engagement of IFN-γ *in vivo*. Collectively, these findings demonstrate that [⁶⁴Cu]Cu-NODA-anti-IFN-γ Db exhibits favorable PK and IFN-γ-specific binding, supporting its utility as a PET imaging agent for noninvasive visualization of IFN-γ-associated immune activity within the TME.

### CD8⁺ T-cell depletion does not reduce tumor uptake of the IFN-γ probe

To distinguish the immune phenotype that may contribute to endogenously secreted IFN-γ, mice received a depletion regimen targeting CD8⁺ T cells, CD4⁺ T cells, and NK cells before CT26 tumor implantation and IFN-γ PET imaging (**Figure 3A**). The rates of tumor growth were similar between control (non-depleted) and depleted CT26 tumors (**Figure 3B**). Imaging with [⁶⁴Cu]Cu-NODA-anti-IFN-γ Db demonstrated significantly different uptake between control and depletion-treated mice with higher tracer accumulation measured in the depletion group (**Figure 3C**). Tumors were excised immediately after imaging and analyzed for the presence of NK cells, CD8^+^ and CD4^+^ T cells. Flow cytometry confirmed near-complete depletion of the CD8⁺ T cells in both tumors and spleens (**Figure 4C-D**). In contrast, the depletion regimen did not significantly reduce CD4⁺ T-cell or NKp46⁺ cell frequencies in either tissue, although a modest, non-significant reduction in tumor-associated CD4⁺ T cells was observed. Depletion treatment also significantly reduced the frequency of PD-L1⁺ cells within the CD45⁻ tumor compartment. These findings indicate that CD8⁺ T cells are not the sole source of PET-detectable IFN-γ in CT26 tumors. Because CD4⁺ T cells and NK cells were preserved, either population could likely contribute to or compensate for the tumoral IFN-γ concentrations.

**Figure 3.**
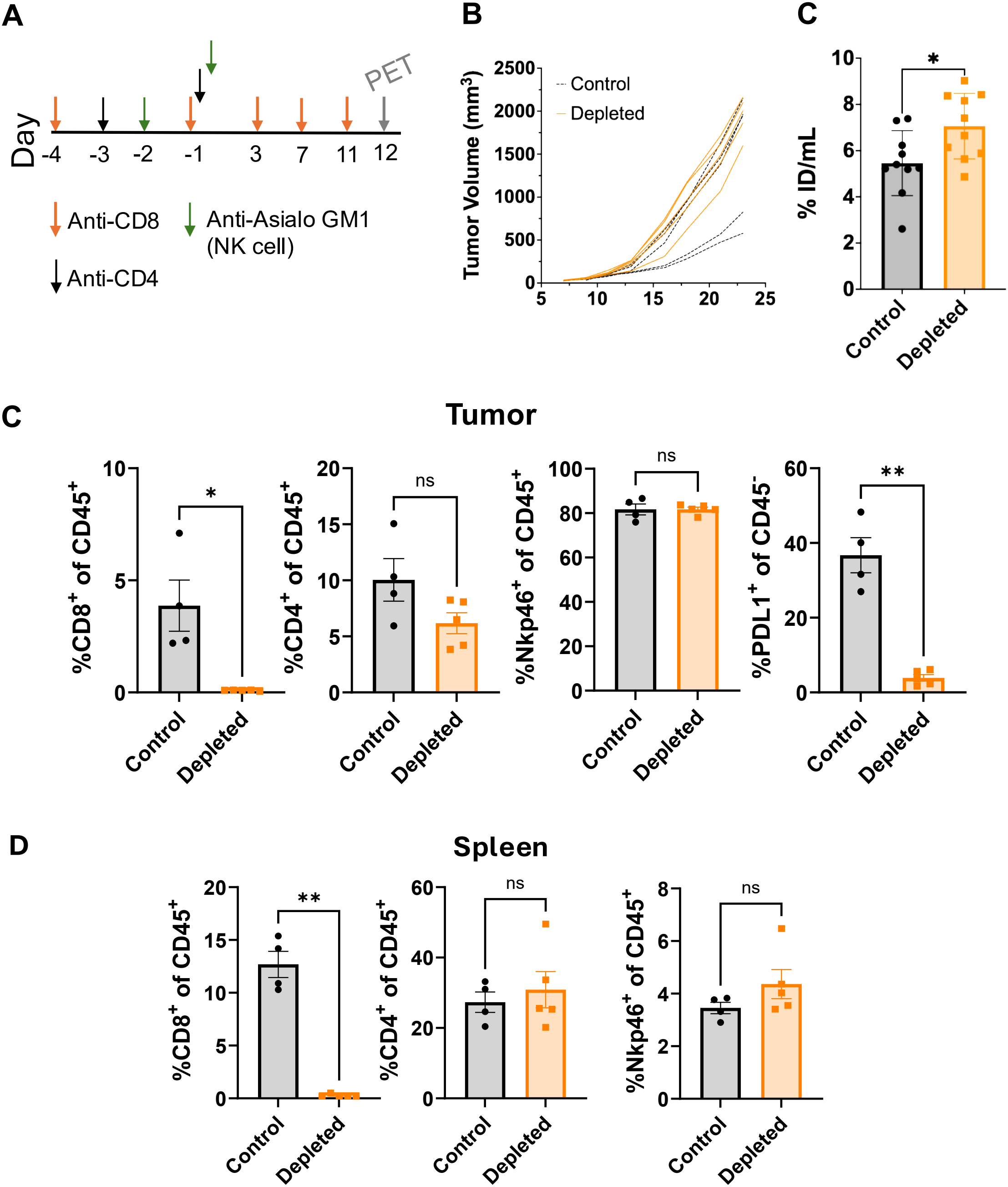
The immune-cell depletion regimen reduces CD8⁺ T cells. **(A)** Treatment scheme to deplete CD8+ T cells. **(B)** CT26 tumor volume plots comparing control (broken black lines) and CD8-depleted mice (orange line). Flow cytometric analysis of CD8⁺ T cells, CD4⁺ T cells, NKp46⁺ cells, and PD-L1⁺ CD45⁻ cells in **(C)** CT26 tumors and **(D)** spleens collected from untreated control and depletion-treated mice following IFN-γ PET imaging. The depletion regimen produced near-complete loss of CD8⁺ T cells in both tissues but did not significantly alter CD4⁺ T-cell or NKp46⁺ cell frequencies. Symbols represent individual mice, and bars represent mean ± SEM. One control subject was excluded from analysis due to insufficient events for reliable quantification; therefore, n=4 controls and n=5 depletion-treated mice were used for these analyzes. Comparisons were performed using Welch’s unpaired two-tailed (t)-test. *P<0.05, **P<0.01; ns = not significant.

**Figure 4.**
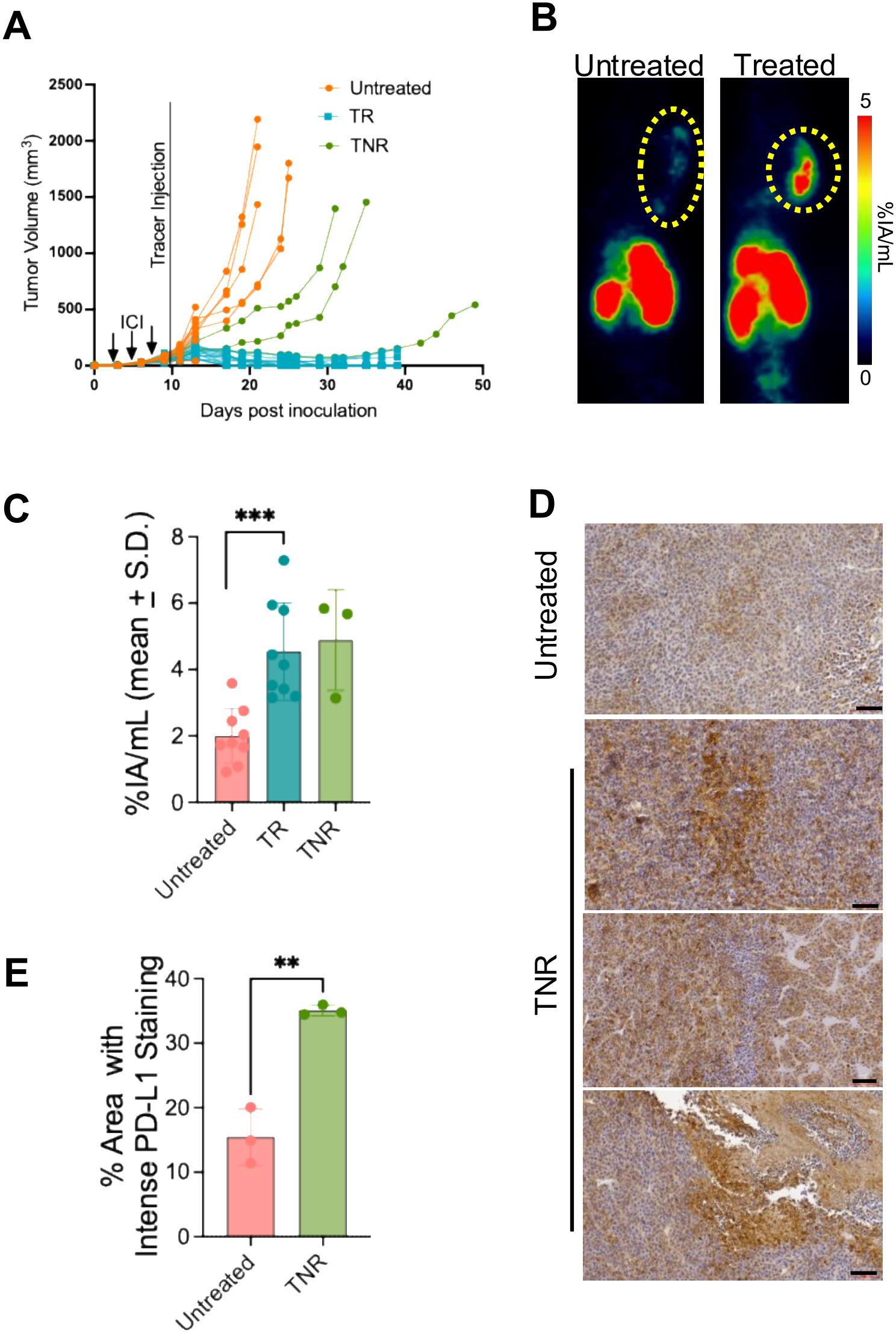
**(A)** Tumor volume measurements showing exponential growth in untreated and treated non-responding (TNR) mice compared to tumor regression in treated responding mice (TR) with the combination of anti-PD-1 and anti-CTLA-4 checkpoint inhibitors. **(B)** PET images of untreated and treated mice at 3 h p.i. and **(C)** VOI analysis demonstrating higher uptake of [⁶⁴Cu]Cu-NODA-anti-IFN-γ Db in the TR group compared to untreated at 3 h p.i. (***P= 0.0004) while TNR tumors display high tracer uptake. **(D)** Immunohistochemistry of PD-L1 expression in TNR tumors compared to a representative untreated tumor. Scale = 60 μm. **(E)** Quantification showed statistically higher staining intensity in TNR tumors (n=3) versus untreated controls (n=3); **P = 0.0016.

### [⁶⁴Cu]Cu-NODA-anti-IFN-γ Db PET measured increased IFN-γ levels in ICB-treated versus untreated tumors

The potential of [⁶⁴Cu]Cu-NODA-anti-IFN-γ Db to monitor response to ICB was investigated. PET imaging studies detecting intratumoral IFN-γ was conducted in tandem with monitoring of tumor growth. In the untreated cohort (n = 9), tumors exhibited a steady increase in size, representing the expected baseline growth pattern (**Figure 4A**). In contrast, the treated cohort (n = 17) showed significant suppression of tumor growth, indicating a favorable therapeutic effect. PET imaging of intratumoral IFN-γ was performed using [⁶⁴Cu]Cu-NODA-anti-IFN-γ Db. The PET images showed differential tracer uptake in tumors from both untreated and treated mice, enabling a clear delineation between the two cohorts (**Figure 4B-C**). The treated mice displayed more than a two-fold increase in tracer accumulation compared to the untreated group at 3 h p.i. These results established [⁶⁴Cu]Cu-NODA-anti-IFN-γ Db as a non-invasive imaging tool capable of monitoring cytokine expression *in vivo* on the same day as probe administration.

Within the treated group, several CT26 tumors (n=3) progressed despite high tracer uptake. Interrogation of PD-L1 expression by IHC revealed increased staining intensities in treated non-responders compared to control untreated tumors (**Figure 4D-E**). This is in agreement with previous studies demonstrating induction of this checkpoint concomitant with IFN-γ expression [34]. This finding further implies that assessment of other dynamic immune biomarkers, aside from delineation of IFN-γ, is necessary for monitoring and predicting responses to ICB.

### [⁶⁴Cu]Cu-NODA-anti-IFN-γ Db PET imaging reflects treatment-induced intratumoral immune activation

Post-imaging quantification of IFN-γ levels by ELISA was quantified from sera (**Figure 5A**) and tumor lysates (**Figure 5B**) obtained from untreated and treated cohorts immediately following the 24 h p.i. imaging session. Similar to the imaging results, *ex vivo* analysis revealed that treated mice exhibited significantly elevated IFN-γ expression in both serum and tumor tissue compared to the untreated group. To further dissect immune activation within the TME, ISH assays were conducted to evaluate *Cd8a* and *Ifng* gene expression (**Figure 5C**). Untreated tumors displayed negligible *Ifng* and *Cd8a*, consistent with an immunologically “cold” tumor state. In contrast, treated tumors demonstrated robust expression of *Ifng* (**Figure 5D**) along with high levels of *Cd8a* (**Figure 5E**) transcripts, indicative of effective recruitment and activation of cytotoxic T lymphocytes. Correlative analysis between PET uptake and Ifng transcripts did not reveal an association. Interestingly, there is a strong proportional relationship between PET uptake and *Cd8a* transcripts (**Figure 5F**). These findings provide validation of the PET probe at both the protein and gene expression level. Enhanced tracer uptake and systemic cytokine release correspond to an active, treatment-induced immune response.

**Figure 5.**
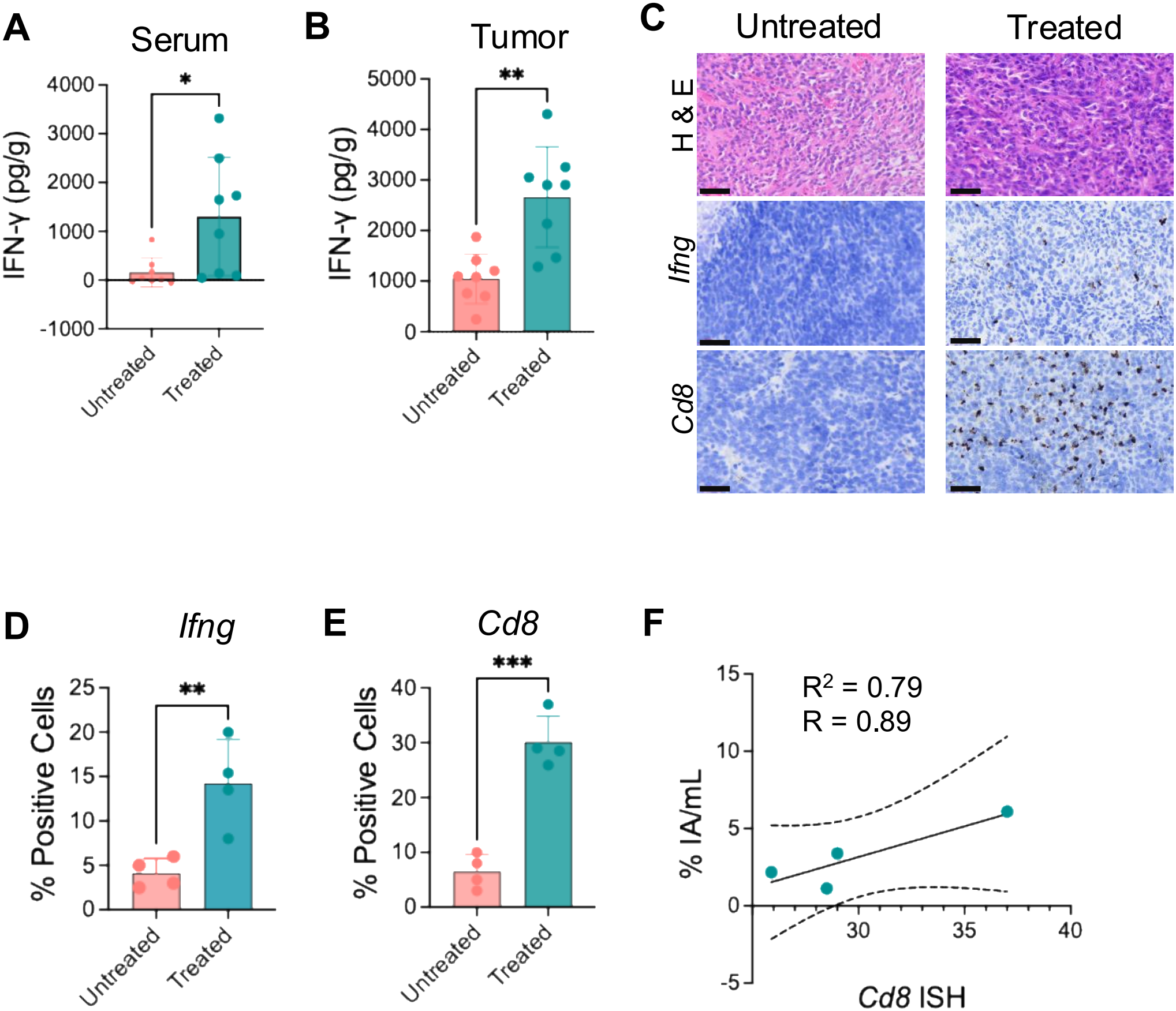
*Ex vivo* validation of intratumoral IFN-γ and CD8. ELISA analyses of (A) sera and **(B)** tumors show a significant increase in IFN-γ in treated mice compared to controls; *P=0.0148; **P=0.0011. **(C)** H&E staining and *in situ* hybridization (ISH) analysis of IFN-γ and CD8 expression in control and treated mice, showing higher levels of CD8 and IFN-γ in the treated group compared to controls (Scale: 30 μm). Quantitative analyses of **(D)** *Ifng* and **(E)** *Cd8* mRNA expression show increased transcript levels in treated mice relative to untreated controls; **P= 0.0084, ***P= 0.0002. **(F)** A strong linear correlation between IFN-γ PET tumor uptake and *Cd8* expression.

### Treatment-induced IFN-γ responses are associated with tumor antigen-specific immune memory

We next examined whether treated mice with high IFN-γ tracer uptake will demonstrate an immune memory response. Mice that achieved complete tumor rejection were subsequently rechallenged with either homologous CT26 (n=5) or heterologous antigen distinct 4T1 (n=3) at 30 days after primary tumor inoculation. 4T1 tumors progressed comparably to naive untreated mice (**Figure 6A**). Conversely, no regrowth of CT26 tumors was detected even after performing a second rechallenge (Day 119) (**Figure 6B**). This selective resistance to CT26, but not 4T1, indicates the presence of tumor-specific immune memory recognition rather than a generalized antitumor response. The absence of *Cd8a* and *Ifng* expression in 4T1 tumor sections, as observed by *in situ* hybridization, further supports that cytotoxic T cell-mediated immunity and IFN-γ-driven memory responses were specific to the original CT26 tumor antigen (**Figure 6C)**.

**Figure 6.**
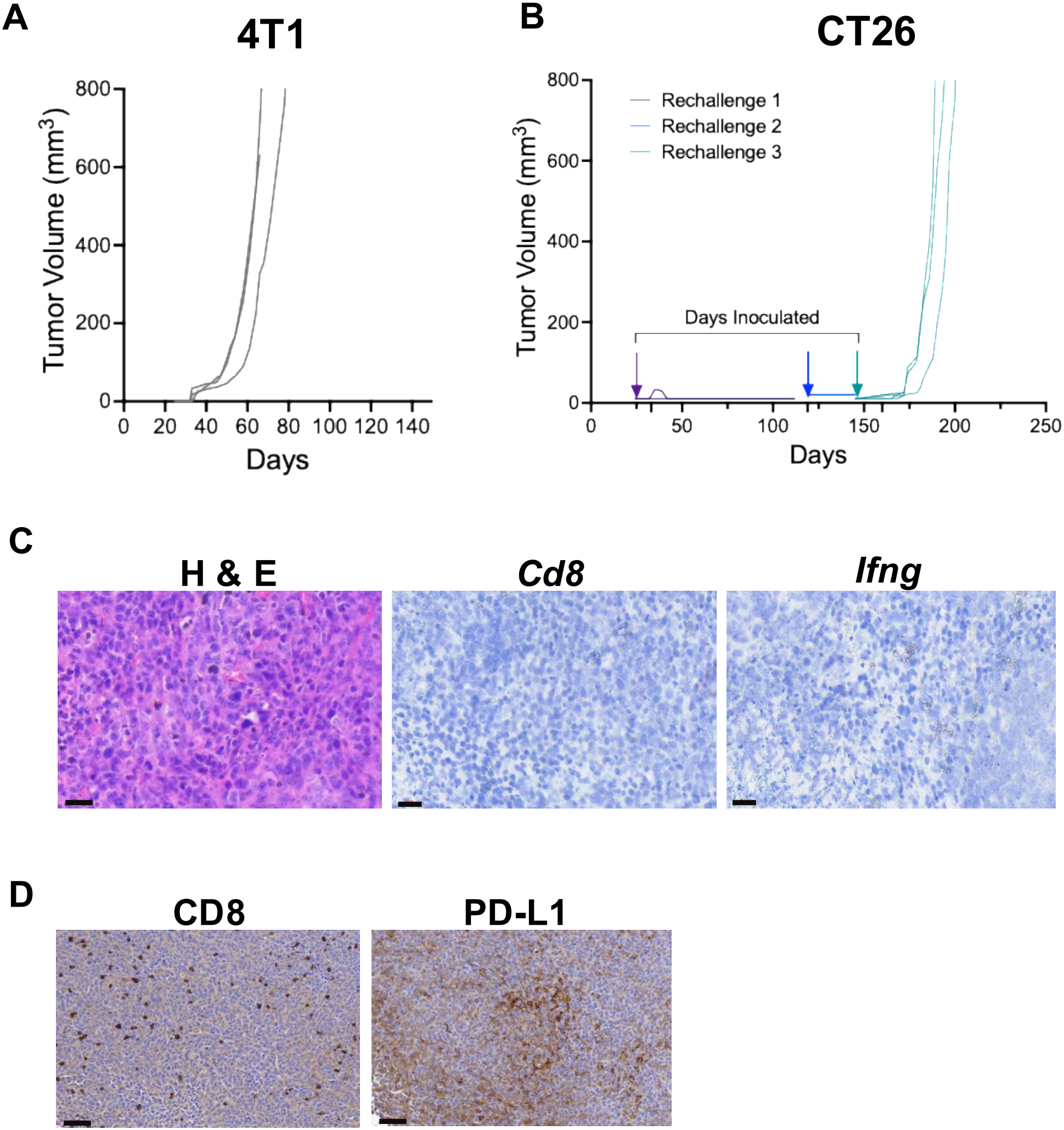
Evaluation of memory response. Mice with complete CT26 tumor rejection post-ICB were subjected to a rechallenge with either **(A)** 4T1 or **(B)** CT26. 4T1 tumors progressed, whereas no tumor growth was observed in mice implanted with CT26 after the first two rechallenges, suggesting tumor-specific memory recognition. Tumor progression was observed after the third rechallenge with CT26. **(C)** H&E staining and *in situ* hybridization (ISH) showing *Ifng* and *Cd8* expression in re-challenged 4T1 tumors (Scale bar: 30 μm). **(D)** Immunohistochemical analysis reveals co-expression of CD8 and PD-L1 in a representative CT26 tumor that progressed after the final rechallenge (Scale bar: 60 μm).

Interestingly, tumor growth was observed in 3 of 5 mice on the third and final CT26 rechallenge (Day 160) (**Figure 6B**). While tumor tissues displayed CD8^+^ T cell infiltration, the lymphocytes are likely in an exhausted state, a consequence of the elevated expression of PD-L1 within the tumor (**Figure 6D**).

### Cytokine profiling reveals a distinct systemic immune signature in ICB responders

High hepatic uptake of [⁶⁴Cu]Cu-NODA-anti-IFN-γ Db limited assessment of peripheral immune responses to ICB by PET imaging. Systemic immune activation was characterized using an orthogonal approach; cytokine and chemokine profiling was performed on spleen lysates from untreated controls (n=8) and mice treated with ICB, stratified as responders (n=6) or non-responders (n=10) based on tumor growth inhibition. Of the 16 analytes meeting prespecified detection criteria, 11 differed significantly among these groups (**Figure. 7; Table S1**). Responders demonstrated significantly higher concentrations of M-CSF, IL-1α, IL-1β, CCL4/MIP-1β, IL-4, CCL3/MIP-1α, VEGF, and TNF-α than both untreated controls and non-responders. CXCL9/MIG was also elevated in responders relative to controls, whereas IL-9 and CCL5/RANTES were lower in responders than in non-responders. No significant differences were detected in eotaxin, IL-2, CXCL10/IP-10, CCL2/MCP-1, or CXCL1/KC. Together, these findings demonstrate that therapeutic response to ICB is associated with a distinct systemic immune signature characterized by coordinated changes in inflammatory cytokines and chemokines rather than generalized immune activation. The marked differences between responders and non-responders suggest that this immune profile reflects therapeutic response rather than ICB exposure alone. Notably, increased CXCL9, an IFN-inducible chemokine associated with effector lymphocyte recruitment, further links systemic immune response with intratumoral IFN-γ response in responding mice.

**Figure 7.**
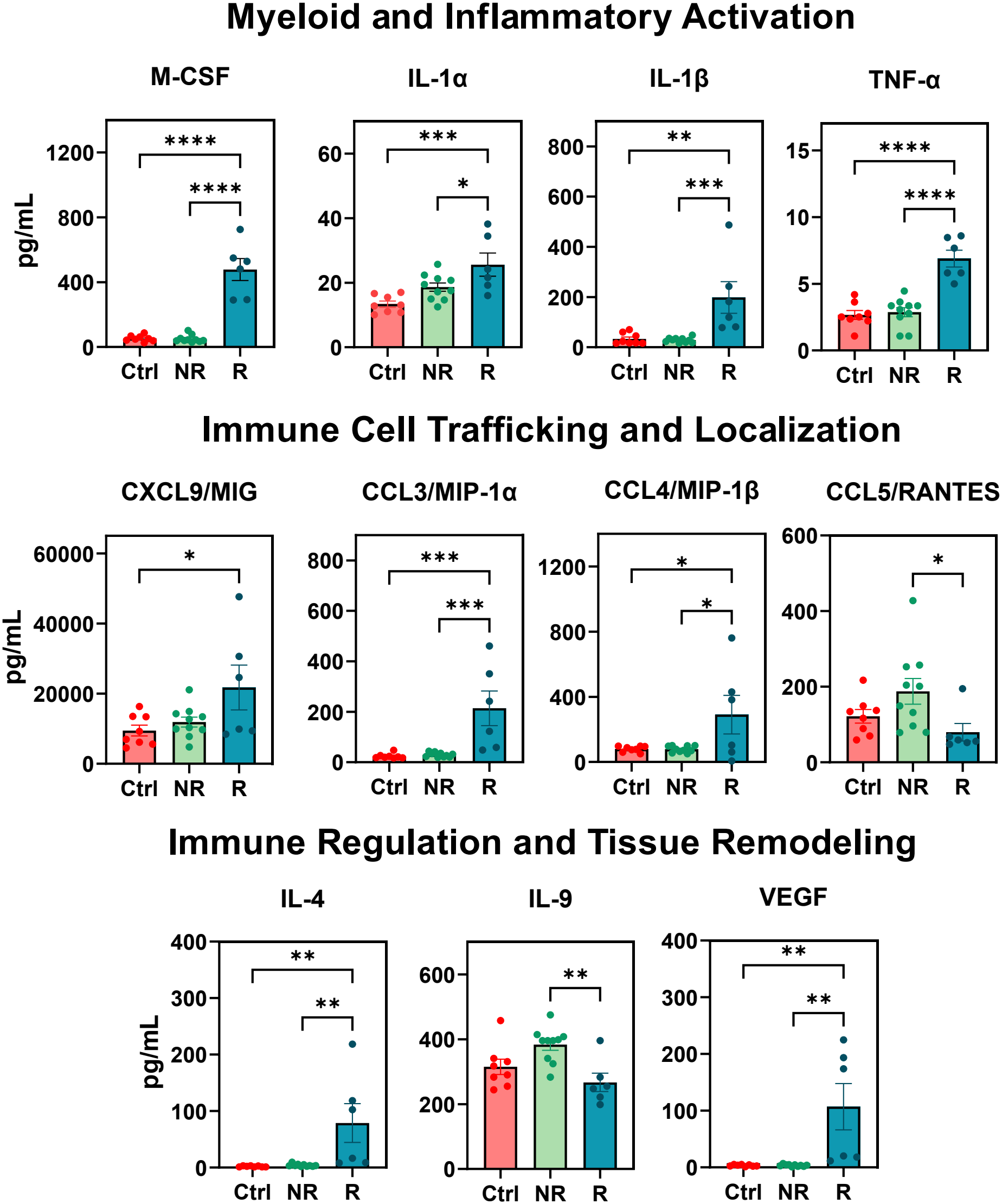
Systemic cytokine and chemokine profiles distinguish responders to immune checkpoint blockade. Cytokine and chemokine concentrations were measured in spleen lysates from untreated controls (Ctrl; (n=8)) and mice treated with a combination of α-PD-1 and α-CTLA-4, stratified as non-responders (NR; (n=10)) or responders (R; (n=6)) based on tumor growth inhibition. For analyzed samples, values below the limit of detection (LOD) were assigned the corresponding LOD. Symbols represent individual animals, and bars represent mean ± SEM. For each analyte, statistical comparisons were performed using one-way ANOVA followed by Tukey’s multiple-comparisons test. *P<0.05, **P<0.01, ***P<0.001, and ****P<0.0001.

## Discussion

This study establishes the second-generation IFN-γ PET imaging agent, [⁶⁴Cu]Cu-NODA-anti-IFN-γ Db, as a specific, stable, and highly sensitive molecular imaging probe capable of noninvasively tracking IFN-γ dynamics within the TME. The Db by itself did not perturb the function of IFN-γ whereas biolayer interferometry demonstrated that both the anti-IFN-γ diabody (Db) and its NODA-conjugated form retained binding to murine IFN-γ. PET imaging scans further demonstrated detectable recognition of IFN-γ at picomolar concentrations. In vivo, [⁶⁴Cu]Cu-NODA-anti-IFN-γ Db showed rapid clearance, with initial liver and kidney uptake followed by progressive elimination, and tumor uptake reached its highest level at 3 h p.i. This relatively early tumor uptake is consistent with previous studies of ^89^Zr-labeled anti-IFN-γ Dbs, in which tumor accumulation also peaked within 1-3 h p.i. [35]. Clear differences are observed at 24 h p.i. where the ^64^Cu-labeled Db displayed decreased uptake, while accumulation was retained with the ^89^Zr counterpart. Despite these differences, the Db platform, whether labeled with ^64^Cu or ^89^Zr, provides faster pharmacokinetics, allowing imaging on the same day of administration in contrast to 72 h p.i. timepoint required for the full-length [⁸⁹Zr]Zr-DFO-anti-IFN-γ mAb. Thus, the shorter imaging window may be advantageous when rapid and serial assessment of IFN-γ distribution is desired, although direct comparisons between tracers labeled with different radionuclides should be interpreted cautiously. Radiochemical stability studies further support 3 h p.i. as an appropriate imaging time for [⁶⁴Cu]Cu-NODA-anti-IFN-γ Db, stemming from the preserved *in vivo* integrity of the radiotracer at this timepoint. Depletion studies revealed that tumor uptake of [⁶⁴Cu]Cu-NODA-anti-IFN-γ Db was retained despite the loss of CD8⁺ T cells from both tumors and spleens. These findings indicate that CD8⁺ T cells are not the sole contributors to PET-detectable IFN-γ in CT26 tumors. Because the depletion regimen did not significantly reduce CD4⁺ T-cell or NKp46⁺ cell frequencies, either or both populations may contribute to the preserved PET signal. However, the current experiment cannot determine whether these cells constitutively maintain or compensate for IFN-γ production following CD8⁺ T-cell loss. Interestingly, CD8⁺ T-cell depletion was accompanied by reduced PD-L1 expression within the CD45⁻ tumor compartment. More in-depth studies are necessary to investigate this phenomenon, which is beyond the scope of this paper.

The tracer accumulation in treated tumors closely correlated with therapeutic efficacy. PET imaging demonstrated significantly increased intratumoral uptake in treated cohorts, consistent with elevated IFN-γ concentrations measured by ELISA and enhanced CD8⁺ T cell infiltration observed via *in situ* hybridization. These findings establish a strong association between tracer signal, cytokine production, and cytotoxic immune activation, supporting the use of this probe as a non-invasive tool that enables monitoring of immunotherapy responses *in vivo*. Beyond acute responses, we explored long-term immune memory responses in subjects with ICB-induced IFN-γ that resulted in complete tumor rejection. Tumor rejection was sustained in these same subjects after two rechallenges with CT26, while a separate cohort failed to reject 4T1 tumors, underscoring preserved homologous antigen-specific immune memory. The absence of *Cd8a* and *Ifng* expression in 4T1 tumors further confirms the lack of effective cytotoxic T cell activation in this context. A third and final rechallenge performed in the same subjects resulted in 3 of 5 mice displaying slow tumor progression. The failed response may be due to chronic antigen exposure, promoting immune exhaustion as evidenced by the PD-L1 expression, or waning T cell memory, that reduce anti-tumor immunity [36,37]. These findings highlight the importance of IFN-γ-driven immune responses in establishing durable, tumor-specific immunity.

Peripheral cytokine profiling revealed a systemic immune signature that distinguished responders from non-responders following combined PD-1 and CTLA-4 blockade of tumors excised post-imaging. Coordinated increases in M-CSF, IL-1α, IL-1β, TNF-α, CCL3/MIP-1α, and CCL4/MIP-1β suggest prominent myeloid activation and recruitment, while increased CXCL9/MIG provides a potential link to CXCR3-dependent effector T-cell trafficking [38]. Similarly, CCL3 and CCL4 can promote recruitment of dendritic cells and CD8⁺ T cells and enhance antitumor immunity [39]. Together, these findings support a model in which therapeutic response involves coordinated myeloid-lymphoid remodeling rather than T-cell activation alone. However, the absence of a corresponding increase in CXCL10/IP-10, argues against generalized activation of the IFN-γ chemokine axis.

Elevated IL-4 and VEGF further suggest that inflammatory activation was accompanied by counter-regulatory, vascular, or tissue-remodeling programs. IL-4 can promote alternative macrophage activation, while VEGF can impair antitumor T-cell function and contribute to resistance to checkpoint blockade [40,41]. Conversely, reduced IL-9 and CCL5/RANTES in responders may reflect altered immune-cell localization or pathway regulation, although their functional significance remains unclear. Because these mediators were measured in whole-spleen lysates, their cellular sources cannot be established, and the findings should be interpreted as a response-associated systemic immune state rather than evidence that these cytokines directly drive therapeutic efficacy.

While these results are highly encouraging, several limitations should be considered. The study was conducted in a murine CT26 model, which may not fully recapitulate the complexity and heterogeneity of human tumors. Additionally, although IFN-γ plays a central role in antitumor immunity, it can also induce immunosuppressive mechanisms, such as PD-L1 upregulation, potentially influencing therapeutic outcomes [28,29]. Thus, stratification of responders from non-responders using this ICB treatment paradigm was not achieved due to upregulation of PD-L1 checkpoint in a subset of treated subjects despite high IFN-γ tracer uptake. Taken together, these findings suggest that other biomarkers are needed in conjunction with IFN-γ PET imaging to comprehensively evaluate responses to ICB and effectively distinguish responders from non-responders. Additionally, this study was unable to establish a correlation between PET and ELISA-detected intratumoral IFN-γ expression because the tumors were harvested at a later timepoint (24 h p.i.) and due to the transient nature of IFN-γ expression may not reflect the concentration detected at 3 h p.i. imaging session. Lastly, IFN-γ tracer described here is only specific to mIFN-γ with negligible cross-reactivity to hIFN-γ, constraining its utility in clinical settings. Nevertheless, this study introduces the first Db specifically engineered to target IFN-γ for same day imaging, representing a significant advancement. By enabling precise, non-invasive visualization of cytokine activity, this platform provides valuable insights into the spatial and temporal dynamics of antitumor immunity. The integration of PET imaging with complementary *ex vivo* validation methods further strengthens the link between systemic biomarkers and localized immune activity, paving the way for future development of clinically relevant immune-imaging approaches.

## Conclusion

In conclusion, [⁶⁴Cu]Cu-NODA-anti-IFN-γ Db represents a reliable and versatile imaging agent for assessing treatment-induced immune activation *in vivo*. Future studies will focus on expanding validation in multiple tumor models and immunotherapy modalities to demonstrate its overall utility as a tool for delineating IFN-γ-mediated anti-tumor immunity and potentially guide therapeutic interventions.

## Acknowledgments

We thank Drs. Lisa Polin, Seongho Kim and Karsten Pilones for insightful discussions, Dr. Sijana Dzinic at WSU AMTEC Core for technical assistance with animal experiments, and the UCLA Immune Assessment Core (IAC) for their technical support, performing the Luminex assay, and the use of the facility.

## Funding

The authors acknowledge the support of this study by the U.S. National Institutes of Health (NIH) grants R37CA220482 (to N.T.V.) and NIH Center grant P30CA22453 to the Barbara Ann Karmanos Cancer Institute and Wayne State University which supported in part the MICR and AMTEC core facilities.

## Declarations

### Ethics Approval

not applicable

### Consent for participation

not applicable

### Data Availability

The data generated in this study is available upon request from the corresponding author. Competing Interests: N.T. Viola is an inventor on US Patent 11,672,877 “In Vivo Immunoimaging of Interferon-gamma”.

---

**Supplementary Table S1.** Cytokine and chemokine concentrations in spleen lysates following immune checkpoint blockade. Cytokine and chemokine concentrations were measured by a 32-plex Luminex assay of spleen lysates isolated from vehicle-treated controls (n=8) and mice treated with a combination of α-PD-1 and α-CTLA-4, stratified as non-responders (n=10) or responders (n=6) based on tumor growth inhibition. Concentrations are reported as mean ± SD in pg/mL, together with the percentage of samples found to be below the assay limit of detection (LOD). Analytes for which no more than 20% of measurements across the complete dataset were below the LOD were included in inferential statistical analyses; analytes not meeting this criterion are reported descriptively. A dash in the concentration column indicates that all measurements were below the LOD; a dash in the “Below LOD” column indicates that all samples were detectable.

| **Analyte** | **Control (n=8)** |  | **Non-Responder (n=10)** |  | **Responder (n=6)** |  |
|  | **Mean (pg/mL)** | **Below LOD (%)** | **Mean (pg/mL)** | **Below LOD (%)** | **Mean (pg/mL)** | **Below LOD (%)** |
|---|---|---|---|---|---|---|
| Eotaxin | 51.2 ± 10.5 | **-** | 59.7 ± 18.4 | **-** | 145 ± 141 | **-** |
| IL-1α | 13.4 ± 2.72 | **-** | 18.6 ± 4.02 | **-** | 25.6 ± 8.78 | **-** |
| IL-1β | 33.3 ± 22.0 | **-** | 28.7 ±9.79 | **-** | 198 ±155 | **-** |
| IL-2 | 5.47 ± 0.99 | **-** | 6.86 ± 1.78 | **-** | 6.33 ± 2.89 | **-** |
| IL-4 | 1.98 ± 1.03 | **-** | 4.10 ± 2.34 | **-** | 78.8 ± 84.2 | **-** |
| IL-9 | 315 ± 67.1 | **-** | 383 ± 53.8 | **-** | 267 ± 69.4 | **-** |
| IP-10 | 135 ± 33.7 | **-** | 133 ± 34.6 | **-** | 114 ± 63.0 | **-** |
| KC | 199 ± 190 | **-** | 90.7 ± 99.4 | **-** | 28.8 ± 10.4 | **-** |
| MCP-1 | 30.9 ± 23.4 | **-** | 20.7± 16.6 | **-** | 40.8 ± 31.9 | **-** |
| MIP-1α | 23.9 ± 10.0 | **-** | 29.7 ± 9.02 | **-** | 214 ± 167 | **-** |
| M-CSF | 53.1 ± 18.9 | **-** | 50.8 ± 22.5 | **-** | 478 ± 166 | **-** |
| MIG | 9.47e<sup>3</sup> ± 4.40e<sup>3</sup> | **-** | 11.9e<sup>3</sup> ± 4.48e<sup>3</sup> | **-** | 21.7e<sup>3</sup> ± 15.6e<sup>3</sup> | **-** |
| RANTES | 122 ± 50.7 | **-** | 188 ± 107 | **-** | 79.6 ± 56.9 | **-** |
| VEGF | 3.38 ± 1.53 | **-** | 3.59 ± 1.76 | **-** | 107 ± 100 | **-** |
| MIP-1β | 80.4 ± 17.7 | **-** | 78.8 ± 19.6 | **-** | 291 ± 289 | 17 |
| TNF-α | 2.66 ± 0.93 | 13 | 2.87 ± 1.07 | 20 | 6.89 ± 1.54 | **-** |
| G-CSF | 13.0 ± 2.64 | 75 | **-** | 100 | 167 ± 75.2 | **-** |
| IL-7 | 5.10 | 88 | 6.04 ± 1.11 | 30 | 5.10 ± 0.40 | 67 |
| IL-10 | **-** | 100 | **-** | 100 | 38.6 | 83 |
| IL-12(p40) | **-** | 100 | **-** | 100 | 5.8 | 83 |
| IFNγ | **-** | 100 | **-** | 100 | 11.0 ± 3.72 | 67 |
| IL-15 | **-** | 100 | - | 100 | 28.7 ± 1.09 | 50 |
| IL-3 | **-** | 100 | **-** | 100 | 2.80 ± 1.00 | 17 |
| LIF | **-** | 100 | **-** | 100 | 78.6 ± 64.0 | **-** |
| IL-5 | **-** | 100 | 2.6 | 90 | 34.7 ± 29.9 | 33 |
| IL-6 | **-** | 100 | 18.9 | 90 | 70.0 ± 36.3 | **-** |
| IL-17 | **-** | 100 | 2.8 | 90 | 3.74 ± 0.93 | - |
| LIX | **-** | 100 | 127 ± 20.7 | 80 | 163 ± 28.5 | 50 |
| MIP-2 | **-** | 100 | 50.5 ± 5.70 | 80 | 56.0 ± 9.07 | - |
| GM-CSF | **-** | 100 | 39.1 ± 12.3 | 80 | **-** | 100 |
| IL-12 (p70) | **-** | 100 | **-** | 100 | **-** | 100 |
| IL-13 | **-** | 100 | **-** | 100 | **-** | 100 |

## Supplementary Files

**Figure S1.**
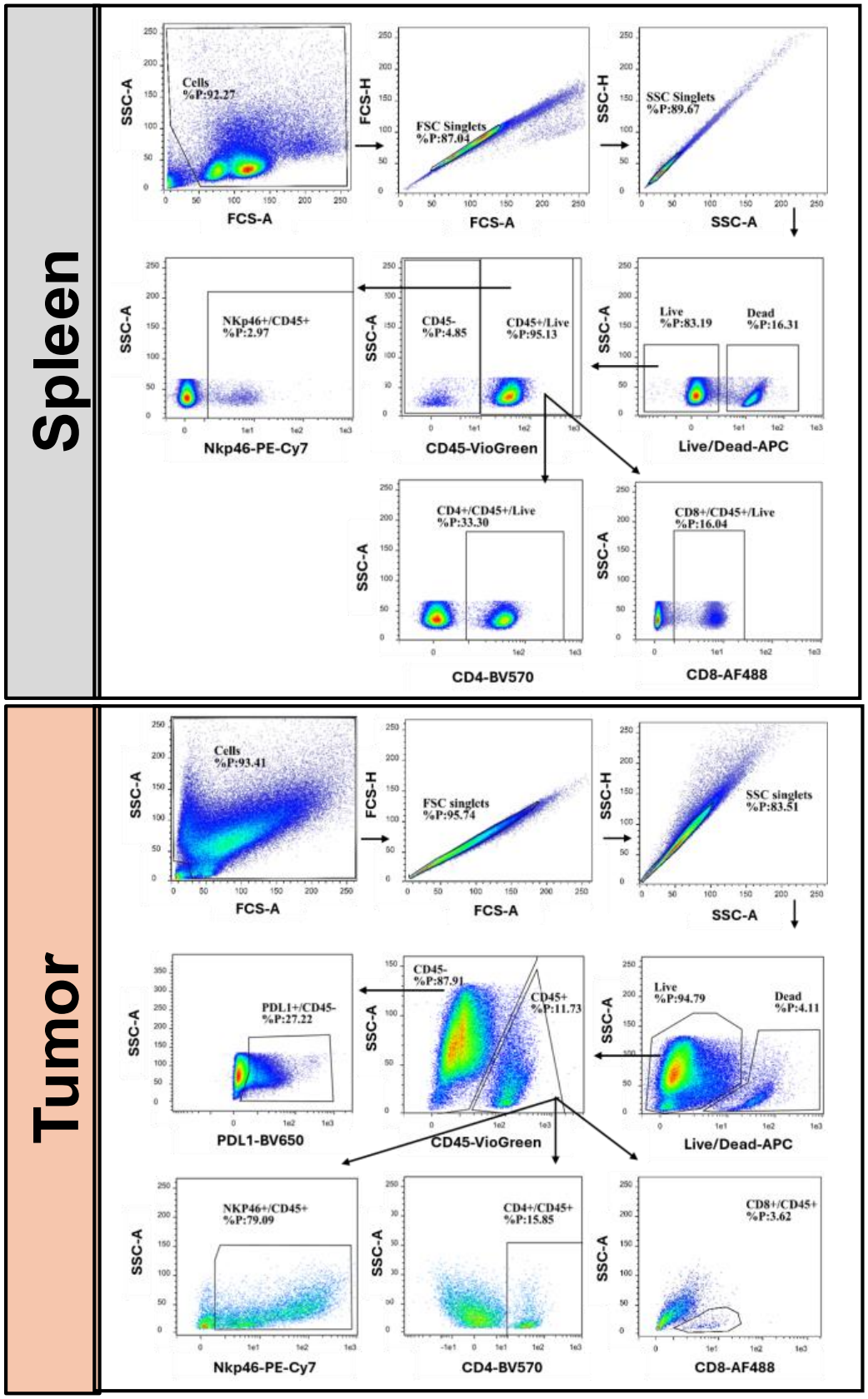
Flow-cytometry gating strategy of spleen and CT26 tumors. Representative gating strategy used to exclude debris, doublets, and nonviable cells. Singlets were sequentially identified using FSC-H versus FSC-A and SSC-H versus SSC-A, followed by selection of live cells. CD4⁺, CD8⁺, and NKp46⁺ populations were quantified within the live CD45⁺ leukocyte compartment in spleens and tumors. PD-L1⁺ cells were quantified within the live CD45⁻ nonimmune compartment of tumors. Values shown represent the percentage of events within the indicated parent gate. FSC, forward scatter; SSC, side scatter.

**Figure S2.**
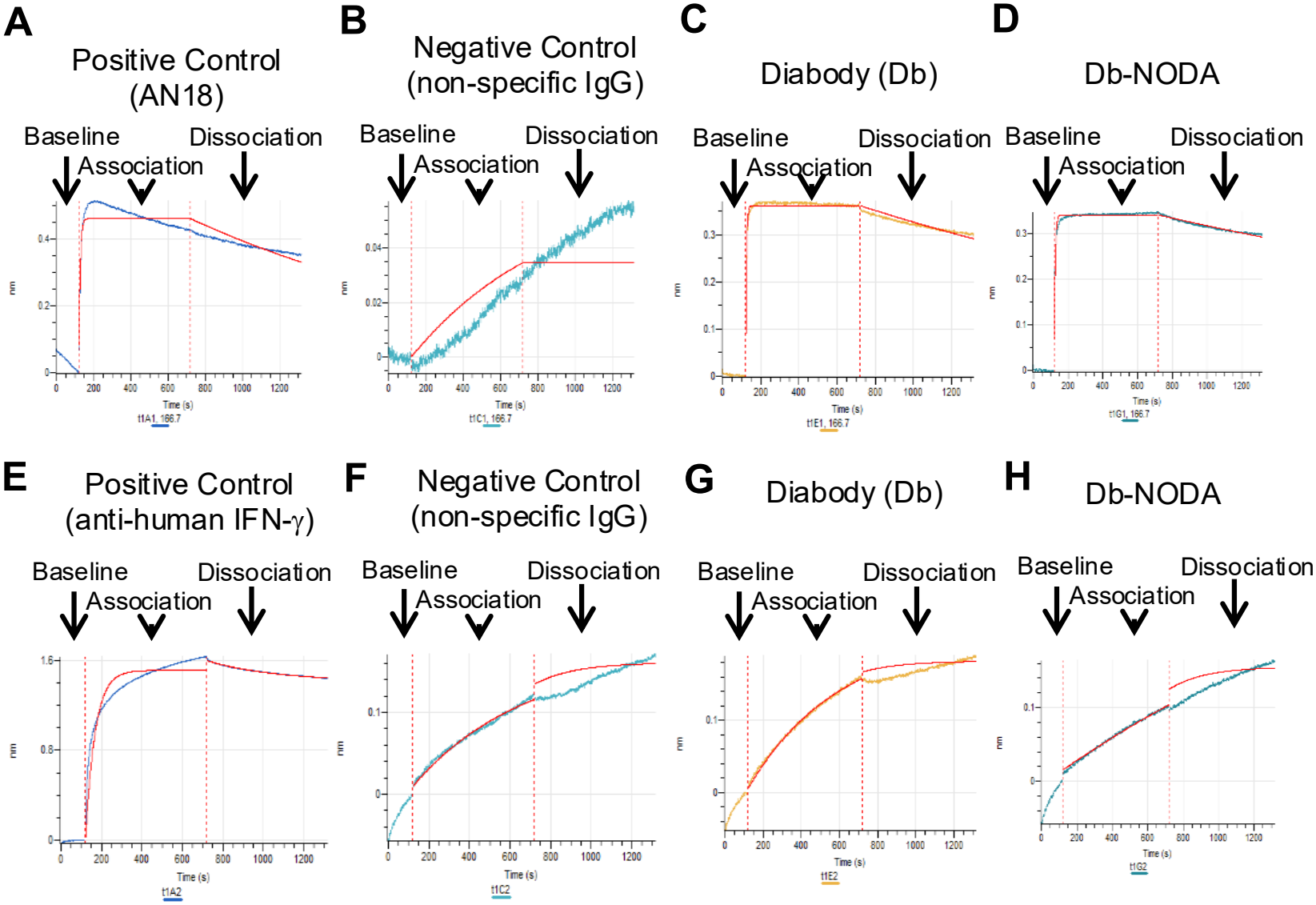
Biolayer interferometry analysis of the diabody (Db) binding to **(A-D)** mouse IFN-γ and **(E-H)** human IFN-γ, showing that the binding is specific to mouse IFN-γ.

**Figure S3.**
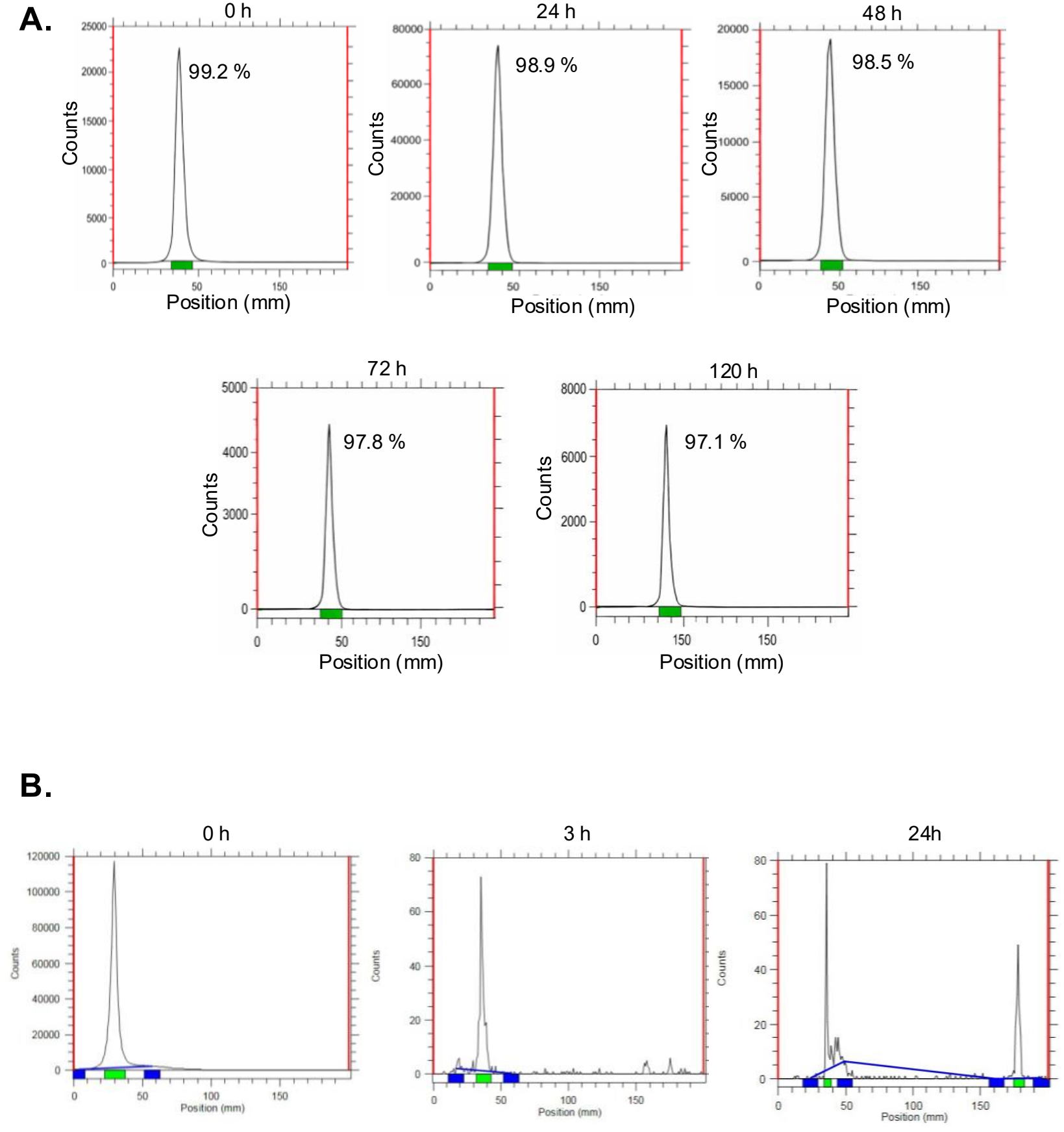
**(A)** Stability of [^64^Cu]Cu-NODA-anti-IFN-γ Db incubated at 37 °C for 0-120 h, showing high stability. **(B)** *In vivo* stability taken from a representative mouse showed intact radiotracer at 3 h p.i. with demetallation observed at 24 h p.i.

**Figure S4.**
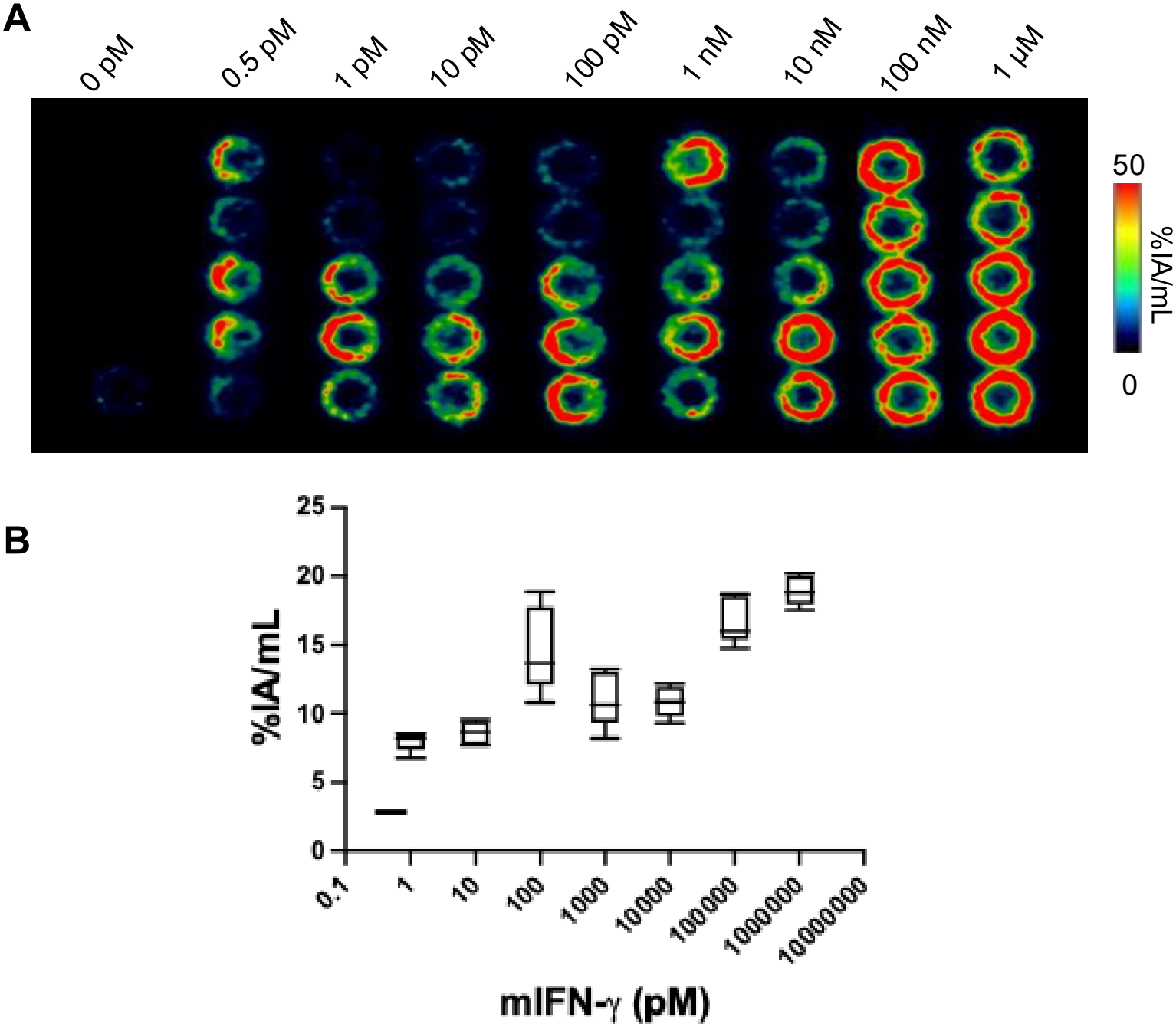
Limit of detection of [⁶⁴Cu]Cu-NODA-anti-IFN-γ Db by PET imaging. **(A)** Tracer binding was assessed across a range of mIFN-γ concentrations. **(B)** Quantification of bound tracer to mIFN-γ display increasing binding as the concentration of mIFN-γ increases, with an observed plateau at >1,000 pM.

