## Supplementary Files for "Next Generation [⁶⁴Cu]Cu-NODA-anti-IFN-g Diabody Annotates IFN-g-driven Response to Immune Checkpoint Blockade via Same-Day PET Imaging"

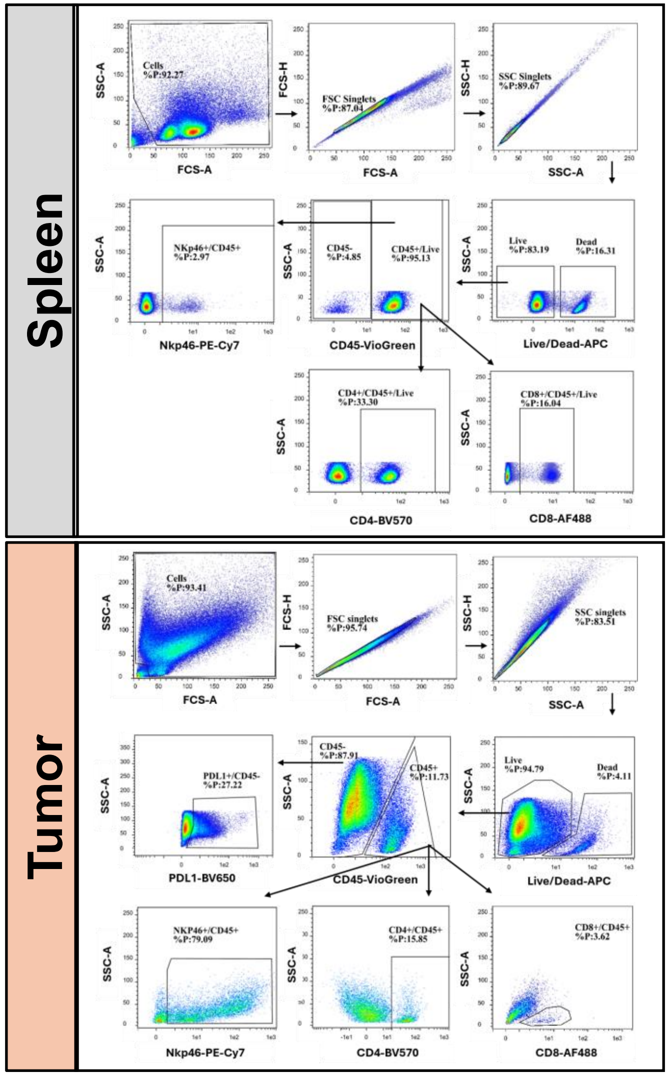


**Figure S1. Flow-cytometry gating strategy of spleen and CT26 tumors.** Representative gating strategy used to exclude debris, doublets, and nonviable cells. Singlets were sequentially identified using FSC-H versus FSC-A and SSC-H versus SSC-A, followed by selection of live cells. $CD4^{+}$, $CD8^{+}$, and $NKp46^{+}$ populations were quantified within the live $CD45^{+}$ leukocyte compartment in spleens and tumors. $PD\text{-}L1^{+}$ cells were quantified within the live $CD45^{-}$ nonimmune compartment of tumors. Values shown represent the percentage of events within the indicated parent gate. FSC, forward scatter; SSC, side scatter.

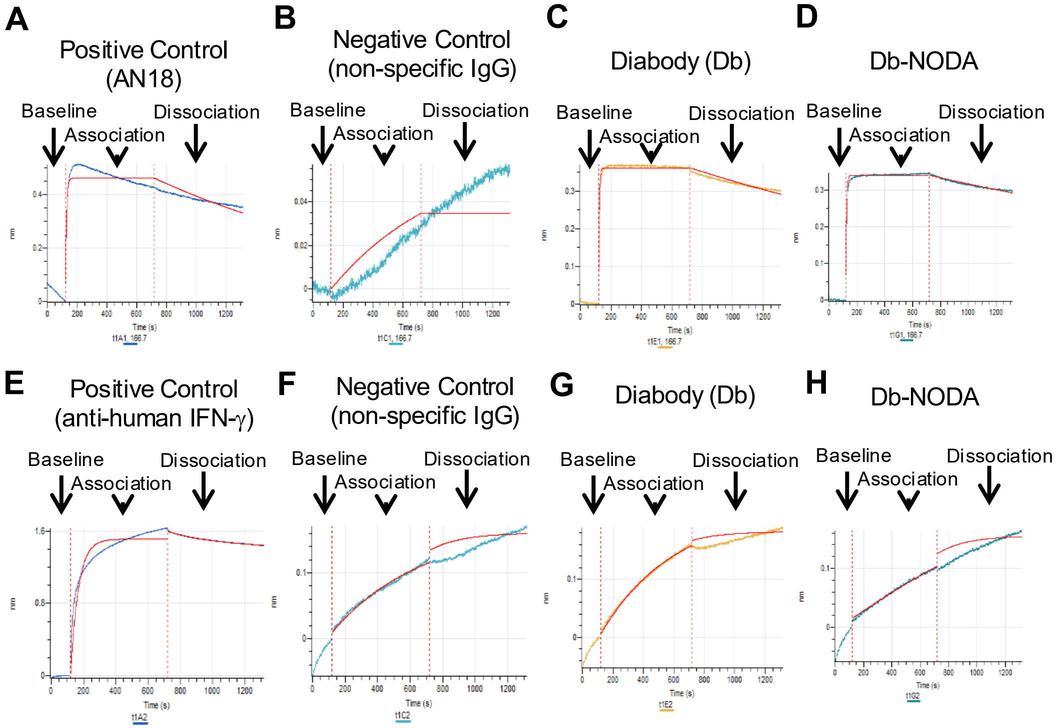


**Figure S2.** Biolayer interferometry analysis of the diabody (Db) binding to **(A-D)** mouse IFN-γ and **(E-H)** human IFN-γ, showing that the binding is specific to mouse IFN-γ.

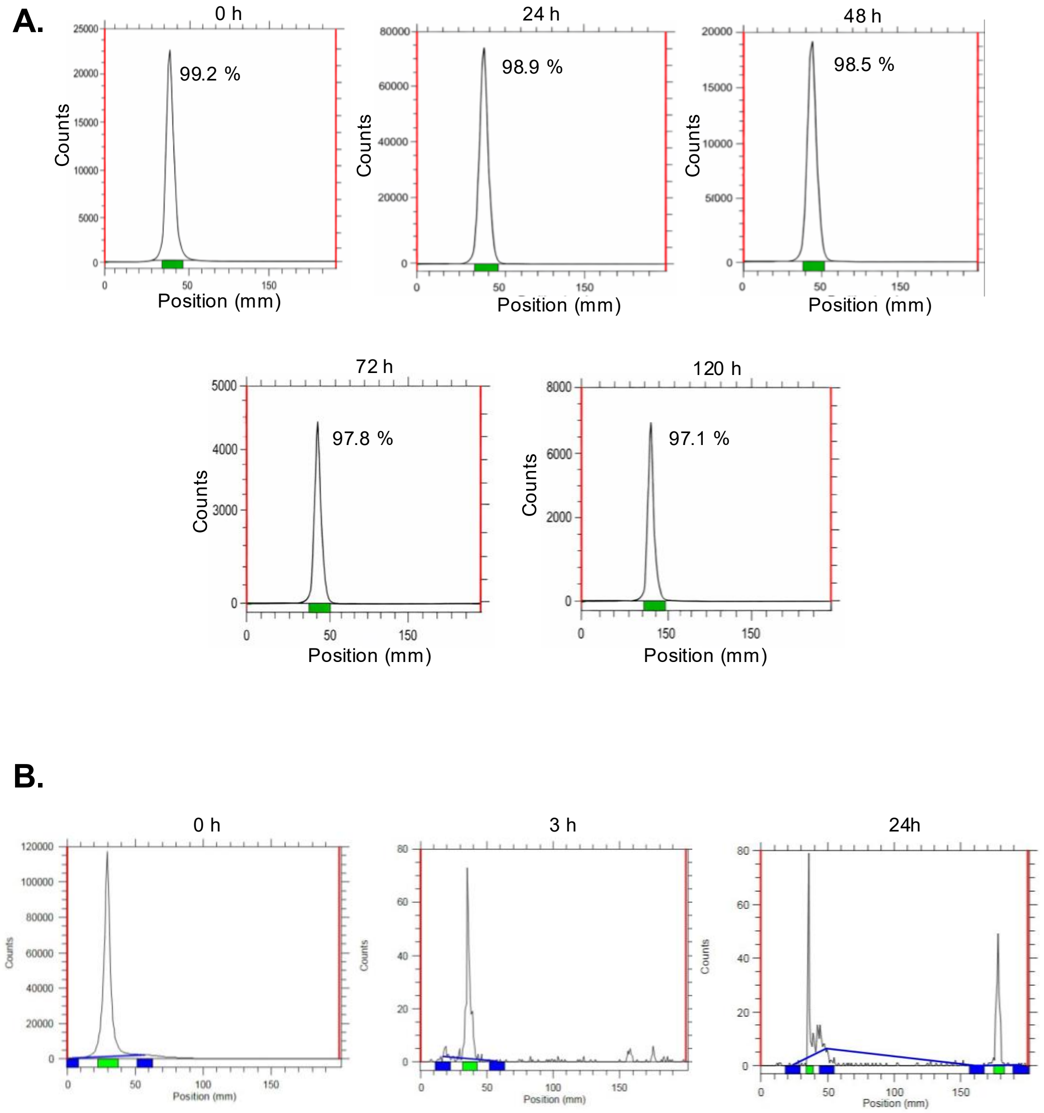


**Figure S3. (A)** Stability of $[^{64}Cu]Cu$-NODA-anti-IFN-$\gamma$ Db incubated at 37 °C for 0-120 h, showing high stability. **(B)** *In vivo* stability taken from a representative mouse showed intact radiotracer at 3 h p.i. with demetallation observed at 24 h p.i.

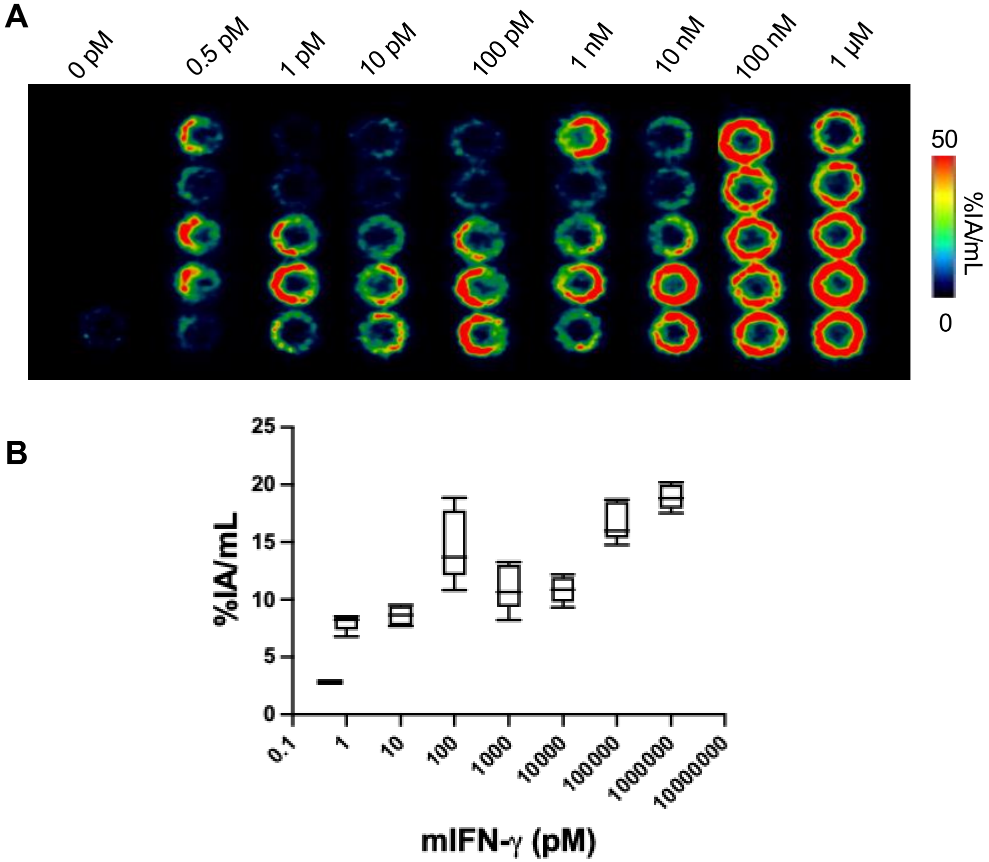


**Figure S4.** Limit of detection of $[^{64}Cu]$Cu-NODA-anti-IFN-γ Db by PET imaging. **(A)** Tracer binding was assessed across a range of mIFN-γ concentrations. **(B)** Quantification of bound tracer to mIFN-γ display increasing binding as the concentration of mIFN-γ increases, with an observed plateau at >1,000 pM.
